# Multi-omic profiling of divergent serotype 3 *Streptococcus pneumoniae* CC180 strains in a murine infection model reveals distinct invasive-associated phenotypes

**DOI:** 10.64898/2026.12.21.772756

**Authors:** Jash Trivedi, Verónica Urdaneta-Páez, Caroline M. Finn, K. Kai McKinstry, Taj Azarian

**Affiliations:** Burnett School of Biomedical Sciences, Division of Molecular Microbiology, College of Medicine, University of Central Florida, Orlando, FL, USA; Burnett School of Biomedical Sciences, Division of Immunity and Pathogenesis, College of Medicine, University of Central Florida, Orlando, FL, USA

**Keywords:** *Streptococcus pneumoniae*, Serotype 3, Clonal Complex 180 (CC180), Pangenome analysis, Dual-RNASeq, Virulence factors, Host-pathogen interactions

## Abstract

*Streptococcus pneumoniae* serotype 3 remains a major cause of pneumonia and invasive pneumococcal disease (IPD) despite inclusion in pneumococcal conjugate vaccines. Most serotype 3 disease is caused by clonal complex 180 (CC180) within Global Pneumococcal Sequence Cluster 12 (GPSC12), a lineage that has undergone substantial clade-level shifts in the post 13-valent pneumococcal conjugate vaccine (PCV13) era. However, the functional mechanisms underlying these epidemiological changes remain incompletely understood. Here, we used an integrative multi-omics approach combining pangenome analysis, in vitro bacterial transcriptomics, dual host-pathogen RNA-seq, and an intranasal murine infection model to compare representative serotype 3 CC180 clade I and clade II strains. Pangenome-informed transcriptomic analysis showed that the representative clade II strain ND6401 carried and expressed accessory loci associated with antimicrobial resistance, mobile genetic elements, and toxin–antitoxin systems, including AbiE and PezAT, suggesting mechanisms that may support persistence, stress tolerance, and ecological fitness. In contrast, the representative clade I strain PT8465 produced a near-threshold infection phenotype in mice; while some animals controlled infection, others progressed to high pulmonary burden, bacteremia, splenic dissemination, and robust pulmonary inflammation. Dual RNA-seq from systemically infected animals identified highly expressed pneumococcal genes associated with host interaction, metal acquisition, metabolism, and proteolysis, including *bgaA*, *pavB*, *phtD*, *eno*, *psaA*, *adcA*, *spxB*, and *pepO*. Host transcriptomes revealed coordinated activation of cytokine signaling, neutrophil recruitment, IL-17, NOD-like receptor, Toll-like receptor, JAK–STAT, TNF, and NF-κB pathways during systemic PT8465 infection. Together, these findings support a model in which acute invasive potential and longer-term ecological fitness are separable traits within serotype 3 CC180/GPSC12, providing functional insight into clade-associated differences in pathogenesis and post-vaccine population dynamics.

**Author summary:** *Streptococcus pneumoniae* serotype 3 remains a major cause of invasive pneumococcal disease despite inclusion in pneumococcal conjugate vaccines. Most serotype 3 disease is caused by closely related CC180/GPSC12 strains, but these strains have diversified into distinct clades with different epidemiological patterns in the post-vaccine era. In this study, we combined comparative genomics, bacterial transcriptomics, dual host-pathogen RNA-seq, and a murine infection model to investigate differences between representative clade I and clade II strains. We found that the representative clade I strain PT8465 produced a near-threshold infection phenotype in mice, with some animals clearing infection while others progressed to systemic dissemination and strong pulmonary inflammation. In contrast, the representative clade II strain ND6401 showed limited acute invasiveness. ND6401 also carried accessory genome features associated with antimicrobial resistance, mobile genetic elements, and toxin–antitoxin systems. These findings support a model in which invasive potential and long-term ecological fitness may be differentiable traits within serotype 3 CC180. More broadly, our results highlight the importance of studying variation in pathogenesis among closely related pneumococcal strains that share the same capsule type and clonal complex.

## Introduction

*Streptococcus pneumoniae* is a frequent asymptomatic colonizer of human nasopharynx but may cause non-invasive and invasive infections (1,2). Among the more than 100 pneumococcal serotypes, serotype 3 is associated with severe disease, high case fatality, and persistent disease burden despite vaccine pressure. Although serotype 3 was included in the 13-valent pneumococcal conjugate vaccine (PCV13), and is retained in newer higher-valency formulations, its incidence has declined less consistently than that of many other vaccine serotypes (3). A distinctive feature of serotype 3 is its large mucoid capsule, which promotes capsule shedding, limits opsonophagocytic killing, and may reduce the functional activity of vaccine-induced antibodies (4–6). Consistent with these properties, surveillance studies across diverse geographic regions, including Canada (7), Denmark (8), Germany (9), United States (US) (10,11), Portugal (12,13), and England and Wales (14) have reported limited or inconsistent reductions in serotype 3 IPD following PCV13 introduction, underscoring a critical gap in our understanding of serotype 3 persistence in vaccinated populations.

Population genomic studies show that serotype 3 is dominated globally by clonal complex 180 (CC180), corresponding to Global Pneumococcal Sequence Cluster 12 (GPSC12), although non-CC180 serotype 3 lineages also contribute to regional disease burden, particularly in under-sampled settings. For example, GPSC10-ST700 serotype 3 isolates have been prominent in Malawi, and recent genomic surveillance in Indonesia identified multiple serotype 3 sequence types and GPSCs outside canonical CC180/GPSC12 (15,16). However, the major post-PCV13 population shifts described in Europe and North America have occurred within CC180/GPSC12. Earlier studies described three principal GPSC12 clades, but expanded global datasets have refined this structure into six phylogenetically distinct clades, highlighting greater genetic heterogeneity within CC180 than previously appreciated (17,18). Because GPSC12 clade nomenclature has been revised across studies, we use nomenclature throughout this manuscript for consistency with our prior work. In this framework, the historically dominant clade I lineage predominated during the pre-PCV13 era, whereas the divergent lineage designated clade II expanded after PCV13 introduction, rising from approximately 20% to more than 40% of CC180 isolates in the US between 2010 and 2014, with similar trends reported in Europe and South America (14,19,20). Consistent with these broader trends, we observed a significant increase in clade II–associated invasive pneumococcal disease (IPD) among adults in the Navajo Nation between the pre- and post-PCV13 periods, while carriage studies demonstrated a parallel increase in clade II prevalence among children (21).

Although the capsular polysaccharide (CPS) is the primary virulence factor of *S. pneumoniae*, the epidemiological success of the expanding clade II lineage is not explained by capsule-associated traits alone. In our prior work, clade I and clade II isolates did not differ in capsule shedding or surface charge, suggesting that clade II expansion is unlikely to reflect a simple capsule-mediated vaccine escape phenotype (19). Instead, clade II isolates differed from clade I isolates in non-capsular features, including surface-exposed protein antigens, antimicrobial resistance determinants, competence-associated variation, and evidence of increased recombination, all of which may influence adaptation under host, vaccine, or antibiotic selective pressures (17, 18,19). These observations point to a more complex evolutionary strategy in which lineage-specific fitness may be shaped by non-capsular genetic variation, rather than by CPS properties alone.

These findings underscore the potential importance of the accessory genome in serotype 3 CC180/GPSC12 adaptation. Accessory genes, defined as the variable fraction of the genome present in some strains but absent in others, are frequently associated with mobile genetic elements (MGEs) and can encode functions that enhance survival under selective pressures such as antibiotic exposure, phage predation, nutrient limitation, or host immunity (24,25). In pneumococci, MGEs can also influence evolvability itself. For example, Kwun and colleagues showed that the φOXC141 prophage, which is common in some GPSC12 clade I populations but is not universally present across clade I datasets, can alter the regulatory RNA csRNA3 and reduce competence induction, thereby limiting transformation and shaping recombination dynamics (18). Although φOXC141 is not a dominant feature of the US clade I isolates examined in our prior work, the present study elucidates how accessory loci may vary within the pneumococcal population structure, putatively modifying evolutionary processes. Whether other accessory genome loci contribute to changes in population structure or disease ecology of clade II serotype 3 remains unclear.

Although serotype 3 was included in PCV13 and retained in newer higher-valency pneumococcal conjugate vaccines, vaccine impact against this serotype has been limited compared with other vaccine-targeted serotypes. Protein-based vaccine candidates, including PspA, PhtD, and PsaA, are being investigated as strategies to broaden protection beyond capsular immunity, but their conservation, expression, and functional relevance across divergent serotype 3 lineages remain incompletely defined (23,26–30). In parallel, host-directed approaches aimed at modulating inflammatory responses during pneumococcal disease are being explored, but these strategies are not lineage- or disease-stage-specific (31–33). A deeper understanding of both bacterial determinants and host responses is therefore needed to explain serotype 3 carriage and disease dynamics. Here, we employed an integrative multi-omics approach combining pangenome analysis, bacterial transcriptomics, dual RNA-seq, and a murine *S. pneumoniae* infection model to compare representative serotype 3 CC180/GPSC12 clade I and clade II strains and investigate how lineage-associated genomic differences relate to infection processes. This framework enabled simultaneous assessment of tissue-specific bacterial burden, pulmonary innate immune activation, and host–pathogen transcriptional dynamics during infection.

## Results

### Accessory genome and in vitro transcriptomic differences between representative clade I and clade II serotype 3 strains

To characterize genomic diversity and transcriptional variability among serotype 3 CC180/GPSC12 pneumococci, we performed a comparative pangenome analysis of nine closed genomes representing two phylogenetically distinct clades (Supplementary Table 1) (34). Pangenome reconstruction identified 1,924 core genes conserved across all strains and 329 accessory genes exhibiting presence–absence variation, reflecting substantial genomic variation within CC180/GPSC12. We then integrated bulk RNA-seq data from PT8465, a representative clade I strain, and ND6401, a representative clade II strain, with the pangenome dataset to identify accessory genes that were both present and transcriptionally active in one representative strain but absent from the other. This analysis identified 67 genes or clusters of orthologous genes (COGs) with strain-specific presence and expression patterns (Figure 1a). A complete list of these genes is provided in Supplementary Table 2. Functional annotation using the EggNOG database revealed that 15.39% of uniquely expressed accessory genes in PT8465 were assigned unknown function, whereas annotated functional categories included carbohydrate metabolism and transport (30.77%) and post-translational modification, protein turnover, and chaperone functions (23.08%) (Figure 1b). Smaller proportions were assigned to defense mechanisms, inorganic ion transport and metabolism, transcription, or lacked database hits. ND6401 exhibited a higher proportion of genes with unknown function (25.94%) and showed enrichment in transcription (12.96%) and replication and repair (12.96%) categories. Additional functional classes, including intracellular trafficking and secretion, translation, defense mechanisms, post-translational modification, amino acid metabolism and transport, and coenzyme metabolism, were represented at lower frequencies. Collectively, these findings indicate that the representative clade I and clade II strains differ in both accessory genome content and expression patterns, providing a basis for investigating lineage-associated differences in infection phenotypes.

**Figure 1.**
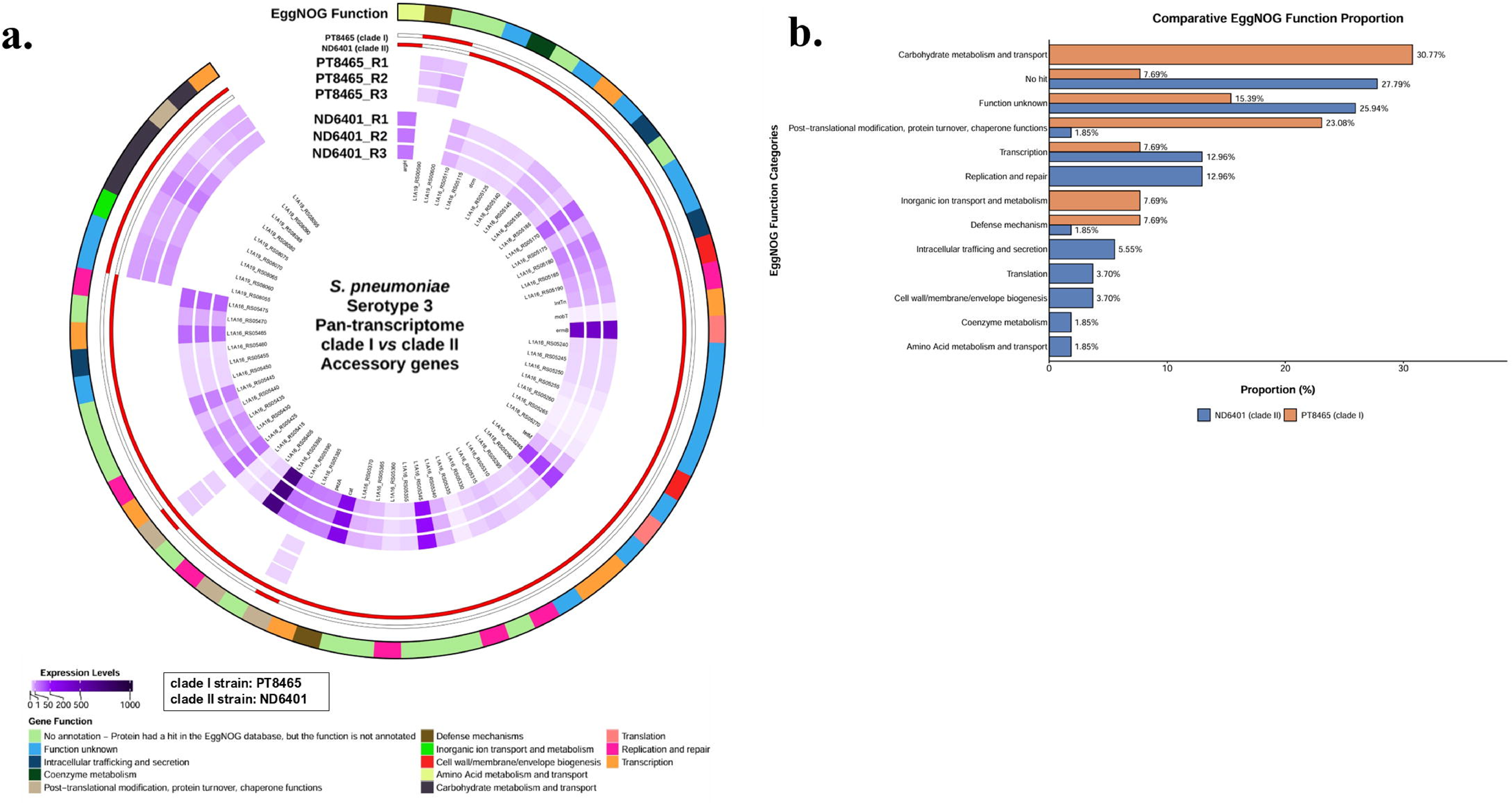
Pan-transcriptomic landscape of accessory genes in representative serotype 3 CC180/GPSC12 clade I and clade II strains. (a) Circular ideogram illustrating accessory gene presence and expression differences between PT8465, a representative clade I strain, and ND6401, a representative clade II strain. The outermost ring depicts EggNOG functional categories. The second ring indicates gene presence or absence across the two strains. The next three inner rings show expression levels, reported as transcripts per million (TPM), across three biological replicates of PT8465, whereas the innermost three rings show TPM values across three biological replicates of ND6401. (b) Bar plot showing EggNOG functional classification of expressed accessory genes in PT8465 and ND6401. Proportions are displayed independently for each strain based on EggNOG annotation categories, highlighting differences in accessory gene functional composition between the representative clade I and clade II strains.

Pan-transcriptomic profiling further revealed marked differences in accessory gene content and expression between PT8465 and ND6401. ND6401, the representative clade II strain, contained and expressed antimicrobial resistance determinants absent in PT8465 including *ermB*, *tetM*, and *cat*, which are associated with resistance to macrolides, tetracyclines, and chloramphenicol, respectively. ND6401 also expressed genes associated with a Tn916-family integrative and conjugative element (ICE), including conjugation-associated proteins, a helix-turn-helix transcriptional regulator, an excisionase, tyrosine-type recombinase/integrase, and conjugation/secretion-associated genes *trbL* and *prgL* (Supplementary Figure 1a). Gene neighborhood analysis revealed co-localization of these conjugation-associated genes, Tn916-like elements, and antimicrobial resistance determinants within a genomic region consistent with a composite ICE-like structure (Supplementary Figure 1b). Several hypothetical proteins with unknown functions were also uniquely expressed in ND6401. Although their roles remain to be determined, their strain-specific presence and expression identify additional accessory genome features that may contribute to lineage-associated adaptation or persistence.

### Toxin–antitoxin systems identify persistence-associated accessory features in ND6401

Pan-transcriptomic analysis of PT8465 and ND6401 revealed distinct presence and expression patterns for genes associated with toxin–antitoxin (TA) systems, including AbiE and PezAT. The AbiE system, composed of the AbiEii toxin and AbiEi antitoxin, was present and transcriptionally detected in ND6401, the representative clade II strain, but was absent or not detected in PT8465 (Supplementary Figure 2a). AbiE-family systems have been implicated in abortive infection, phage defense, growth modulation, and bacterial persistence, suggesting that this locus may contribute to stress tolerance or ecological fitness in ND6401 (35). The PezAT system also differed between the two representative strains. Both PT8465 and ND6401 expressed *pezT*, which encodes a toxin that can phosphorylate UDP-*N*-acetylglucosamine and interfere with peptidoglycan synthesis (36). However, the corresponding antitoxin gene, *pezA*, was detected and expressed only in ND6401 under the conditions tested (Supplementary Figure 2b). This pattern suggests potential differences in PezAT locus structure or regulation between PT8465 and ND6401. In ND6401, co-expression of *pezT* and *pezA* is consistent with a complete, regulated PezAT module, which may support survival during stress by modulating growth or persistence-associated phenotypes. In contrast, the apparent absence or lack of detectable *pezA* expression in PT8465 should be interpreted cautiously pending confirmation across additional clade I genomes and experimental validation of locus integrity. Together, these findings identify TA-associated accessory features that may contribute to persistence, stress tolerance, or defense in the representative clade II strain, and provide candidate loci for future functional studies.

### Representative clade I and clade II serotype 3 strains differ in dissemination and pulmonary immune activation in a murine infection model

To compare bacterial dissemination and host immune responses during serotype 3 infection, we used a murine infection model using C57BL/6J mice. We first performed dose-ranging experiments to identify an inoculum that produced measurable disease while preserving animals for downstream bacterial burden, immune profiling, and dual RNA-seq analyses. Mice were intranasally inoculated with 50 µL of bacterial suspension containing serial doses of PT8465, a representative clade I serotype 3 strain; ND6401, a representative clade II serotype 3 strain; or D39, a serotype 2 laboratory reference strain. Both serotype 3 strains produced dose-dependent lethality, with mortality occurring within 2–5 days at higher delivered doses and no lethality at the lowest doses tested. At the intermediate inoculum of approximately 5 × 10³ CFU per mouse, PT8465 produced greater mortality than ND6401, whereas D39 showed reduced lethality relative to the serotype 3 strains (Supplementary Figure 3a–c). Based on these results, we selected ∼5 × 10³ CFU per mouse, delivered intranasally in 50 µL PBS, as the standardized intermediate dose for subsequent experiments because it produced measurable disease while allowing discrimination of strain-associated differences in severity, dissemination, and host response.

Using the selected intermediate inoculum of ∼5 × 10³ CFU per mouse, we next challenged 32 mice divided into four groups: PT8465, ND6401, D39, and uninfected controls, with eight mice per group. Animals were euthanized at 3 days post-infection (dpi). Five mice per group were allocated for bacterial burden quantification in lung, spleen, and blood and for dual RNA-seq or host transcriptomic analysis, while the remaining three mice per group were used for pulmonary immune profiling by flow cytometry.

Bacterial burden analysis revealed distinct dissemination patterns between PT8465 and ND6401. Among PT8465-infected mice, two of five animals developed systemic infection, with high bacterial burdens in the lungs, spleen, and blood. The remaining three PT8465-infected animals had no detectable bacterial recovery from the sampled compartments at 3 dpi. In contrast, ND6401-infected mice showed limited bacterial recovery: four of five animals had no detectable burden in lung, spleen, or blood, while one animal had low-level, lung-restricted bacterial recovery without detectable systemic dissemination. D39-infected mice also showed limited bacterial recovery, with lung and blood CFU detected in only one animal.

Flow cytometry immunophenotyping using a gating strategy to focus on live lung leukocytes described in previously (37,38) revealed corresponding differences in pulmonary immune activation. PT8465-infected mice showed increased recruitment or expansion of multiple immune cell populations, including neutrophils, natural killer cells, eosinophils, γδ T cells, macrophages, and dendritic cells compared with the other infection groups and uninfected controls (Figure 2). In contrast, ND6401- and D39-infected mice showed attenuated immune cell responses across these populations, consistent with their lower bacterial burdens at 3 dpi. These findings indicate that systemic progression in PT8465-infected animals was associated with robust pulmonary immune activation, whereas ND6401 infection produced limited inflammatory activation under the same experimental conditions.

**Figure 2.**
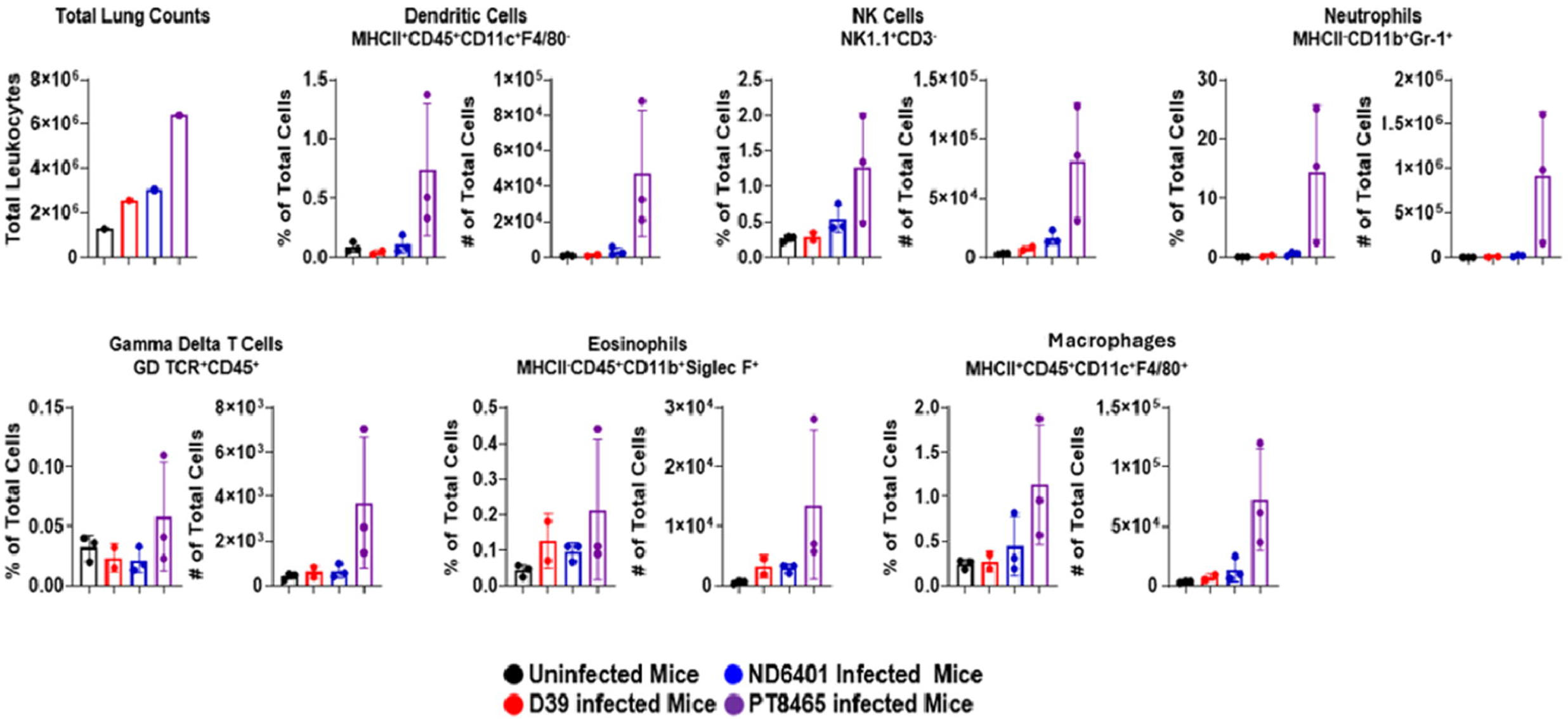
Pulmonary immune cell responses differ between mice infected with representative clade I and clade II serotype 3 strains. C57BL/6J mice were intranasally challenged with ∼5 × 10³ CFU per mouse, delivered in 50 µL PBS, of PT8465, a representative serotype 3 clade I strain; ND6401, a representative serotype 3 clade II strain; D39, a serotype 2 laboratory reference strain; or vehicle control. Lung homogenates were collected at 3 days post-infection and analyzed by flow cytometry. Quantification of neutrophils, alveolar macrophages, dendritic cells, natural killer cells, eosinophils, and γδ T cells is shown as mean ± SD across biological replicates. PT8465-infected mice showed increased pulmonary immune cell recruitment compared with ND6401-, D39-, and mock-infected mice, consistent with greater bacterial dissemination in a subset of PT8465-infected animals.

Collectively, these experiments show that PT8465, the representative clade I strain, produced systemic dissemination and robust pulmonary immune activation in a subset of infected mice, whereas ND6401, the representative clade II strain, showed limited bacterial recovery and attenuated inflammatory activation at 3 dpi under the same conditions. These findings suggest a model in which PT8465 can cross a threshold from localized infection to acute invasive disease, while ND6401 exhibits lower acute invasive capacity in this experimental setting.

### Dual RNA-seq identifies host and bacterial transcriptional signatures associated with PT8465 systemic infection

To investigate the molecular underpinnings of the divergent infection outcomes observed between clade I and clade II strains, we performed dual-RNAseq analysis on lung tissues collected from the same mice groups that were used for bacterial burden analysis. Adapter removal, exclusion of reads with Phred scores <30, and filtering of short fragments (<100 bp) yielded high-quality datasets. Alignment to the *Mus musculus* GRCm39 reference genome using STAR v2.7.11b (39) resulted in an overall alignment rate of 95%. Across samples, more than 90% of reads mapped uniquely to a single genomic location in the GRCm39 reference genome, indicating high-quality sequencing alignment (Supplementary Figure 4). Unmapped reads were classified taxonomically using Kraken2 (40) and aligned against a curated *S. pneumoniae* serotype 3 pangenome. Consistent with bacterial burden analysis, bacterial transcripts were detected in the same two clade I (PT8465)-infected mice that exhibited systemic dissemination to blood and spleen. In these samples, approximately 0.6–1.5% of total unmapped reads were mapped to the PT8465 reference genome, and the bacterial transcripts aligned to more than 1,200 PT8465 genes, indicating widespread bacterial transcriptional activity during invasive infection. In contrast, no bacterial reads were recovered from clade II (ND6401)- or D39-infected animals. Very few bacterial reads were recovered from PT8465-infected mice that cleared the infection, which were not sufficient for meaningful quantification.

### Bacterial virulence-associated genes are highly expressed during PT8465 systemic infection

Analysis of bacterial gene expression in the two PT8465-infected mice with systemic dissemination identified highly expressed transcripts associated with host interaction, nutrient acquisition, metabolism, and proteolysis. Transcript abundance was normalized as transcripts per million (TPM), and genes with >100 TPM were grouped into functional categories, including surface-associated proteins, metal-binding proteins, metabolic enzymes, and proteases (Figure 3). Highly expressed surface-associated genes included *bgaA*, *pavB*, *phtD*, and *eno*, which encode proteins implicated in host-cell adhesion, extracellular matrix binding, and complement modulation (40–43). Genes involved in metal acquisition and nutritional immunity, including *psaA*, *adcA*, and members of the *zmp* family, were also highly expressed (44–46). In addition, *spxB*, which encodes pyruvate oxidase, and *pepO*, encoding an endopeptidase associated with host interaction and immune modulation, showed high transcript abundance during systemic infection (47–50). The top highly expressed virulence-associated genes and their putative functions are summarized in Table 1, and the complete list of highly expressed genes is provided in Supplementary Table 3. Together, these data provide a transcriptional snapshot of the representative clade I strain PT8465 during invasive disease and identify bacterial factors that may contribute to host interaction, immune evasion, nutrient acquisition, and dissemination.

**Figure 3.**
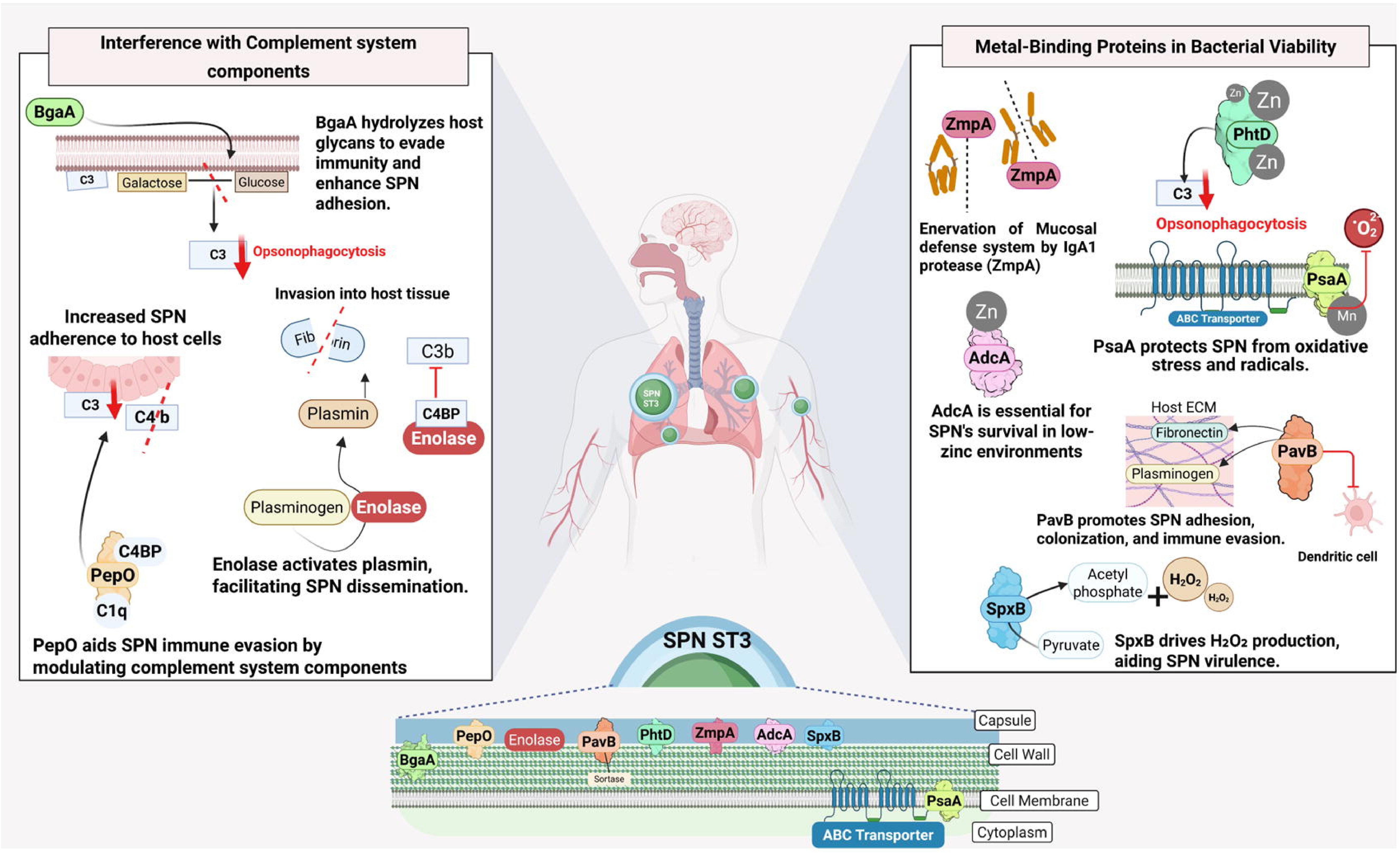
Virulence-associated bacterial factors highly expressed during PT8465 systemic infection. The schematic summarizes selected *S. pneumoniae* proteins encoded by transcripts highly expressed in lung tissue from PT8465-infected mice that developed systemic dissemination. Proteins are grouped by putative functional category. The left panel shows surface-associated proteins and enzymes implicated in host interaction, adhesion, immune modulation, or tissue invasion, including BgaA, enolase, and PepO. The right panel highlights proteins associated with metal acquisition, divalent cation homeostasis, and stress adaptation, including AdcA, PsaA, ZmpA, and PhtD. Together, these proteins represent candidate virulence-associated factors expressed by the representative clade I strain PT8465 during invasive infection.

**Table 1.**
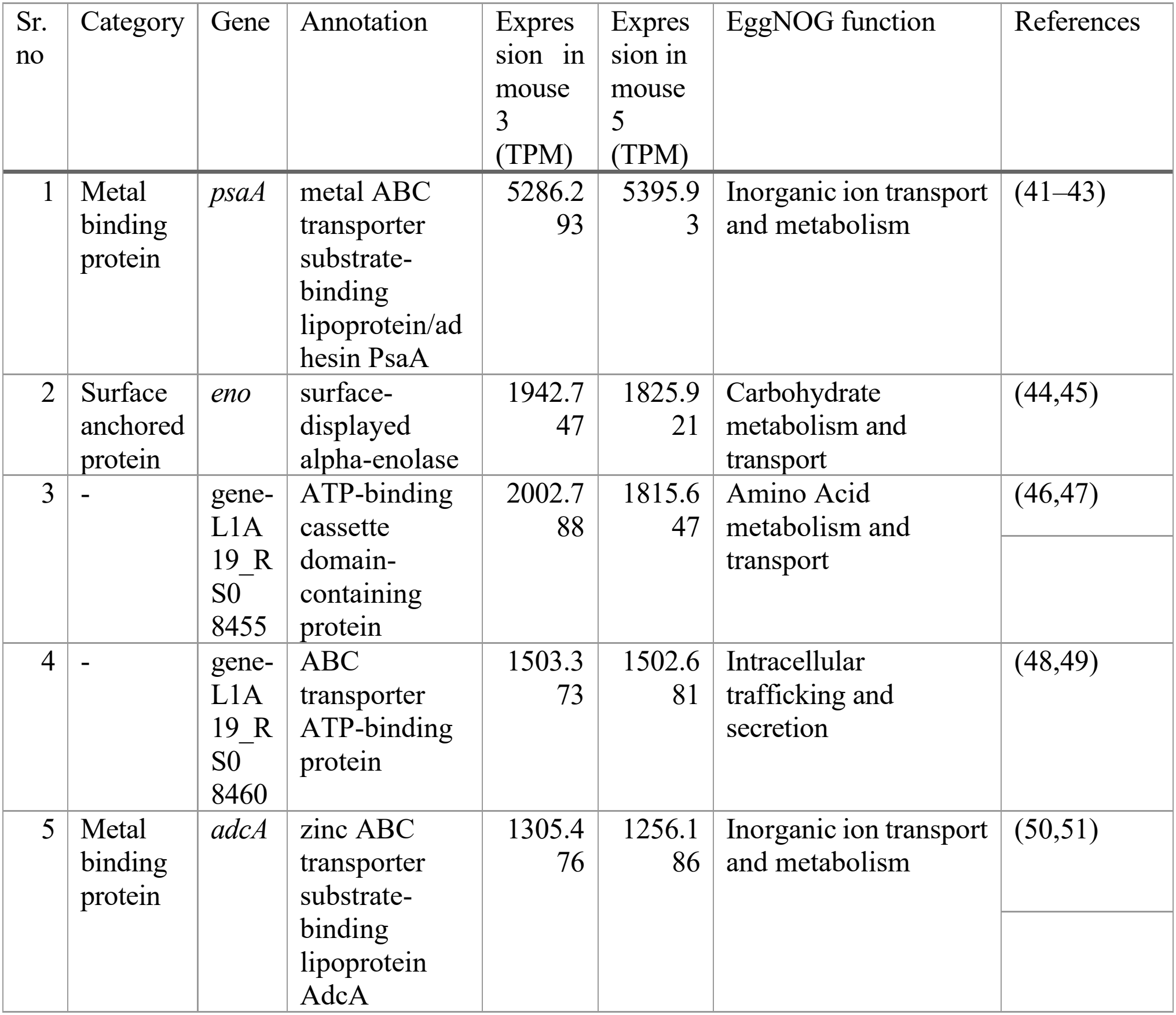
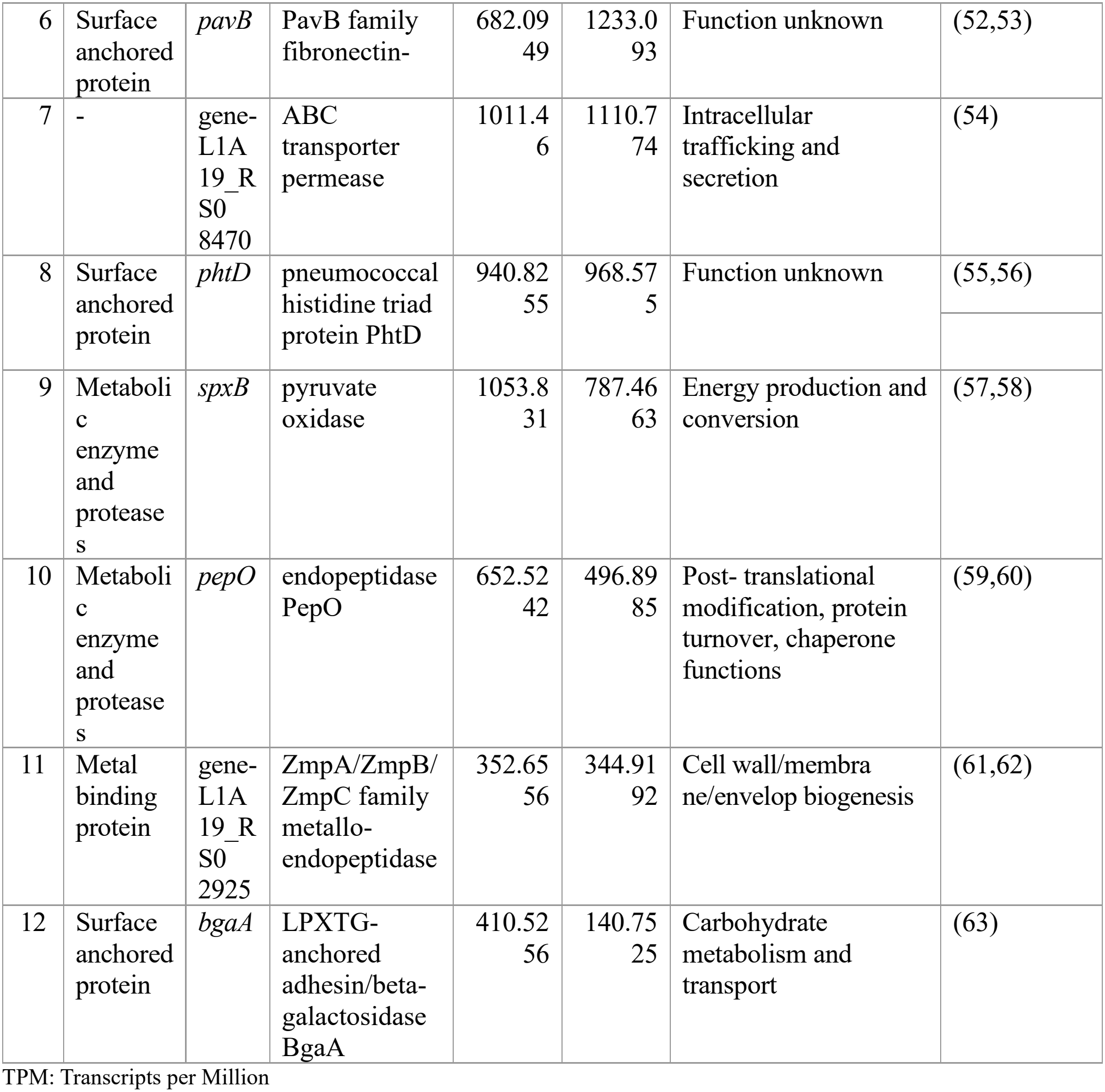
Top highly expressed virulence factors during *S. pneumoniae* serotype 3 clade I systemic infection in mice.

| Sr. no | Category | Gene | Annotation | Expression in mouse 3 (TPM) | Expression in mouse 5 (TPM) | EggNOG function | References |
|---|---|---|---|---|---|---|---|
| 1 | Metal binding protein | *psaA* | metal ABC transporter substrate-binding lipoprotein/adhesin PsaA | 5286.293 | 5395.93 | Inorganic ion transport and metabolism | (41–43) |
| 2 | Surface anchored protein | *eno* | surface-displayed alpha-enolase | 1942.747 | 1825.921 | Carbohydrate metabolism and transport | (44,45) |
| 3 | - | gene-L1A19_RS0 8455 | ATP-binding cassette domain-containing protein | 2002.788 | 1815.647 | Amino Acid metabolism and transport | (46,47) |
| 4 | - | gene-L1A19_RS0 8460 | ABC transporter ATP-binding protein | 1503.373 | 1502.681 | Intracellular trafficking and secretion | (48,49) |
| 5 | Metal binding protein | *adcA* | zinc ABC transporter substrate-binding lipoprotein AdcA | 1305.476 | 1256.186 | Inorganic ion transport and metabolism | (50,51) |
| 6 | Surface anchored protein | *pavB* | PavB family fibronectin- | 682.0949 | 1233.093 | Function unknown | (52,53) |
| 7 | - | gene-L1A19_RS0 8470 | ABC transporter permease | 1011.46 | 1110.774 | Intracellular trafficking and secretion | (54) |
| 8 | Surface anchored protein | *phtD* | pneumococcal histidine triad protein PhtD | 940.8255 | 968.575 | Function unknown | (55,56) |
| 9 | Metabolic enzyme and proteases | *spxB* | pyruvate oxidase | 1053.831 | 787.4663 | Energy production and conversion | (57,58) |
| 10 | Metabolic enzyme and proteases | *pepO* | endopeptidase PepO | 652.5242 | 496.8985 | Post- translational modification, protein turnover, chaperone functions | (59,60) |
| 11 | Metal binding protein | gene-L1A19_RS0 2925 | ZmpA/ZmpB/ZmpC family metallo-endopeptidase | 352.6556 | 344.9192 | Cell wall/membra ne/envelop biogenesis | (61,62) |
| 12 | Surface anchored protein | *bgaA* | LPXTG-anchored adhesin/beta-galactosidase BgaA | 410.5256 | 140.7525 | Carbohydrate metabolism and transport | (63) |

TPM: Transcripts per Million

### Host transcriptional signatures distinguish PT8465 systemic infection from recovery and uninfected controls

Host transcriptomic analysis revealed infection outcome–dependent stratification. Principal component analysis (PCA) was performed with samples labeled as systemic infection, recovered infection, or uninfected control. The two PT8465-infected mice with systemic dissemination and detectable bacterial transcripts clustered distinctly from recovered PT8465-infected mice and uninfected controls (Figure 4a), indicating a host transcriptional state associated with invasive disease. Recovered PT8465-infected mice clustered separately from systemically infected animals but closer to uninfected controls, consistent with partial transcriptomic return toward baseline following bacterial clearance. The first two principal components explained 93% of total variance, highlighting the magnitude of host transcriptional remodeling associated with systemic PT8465 infection.

**Figure 4.**
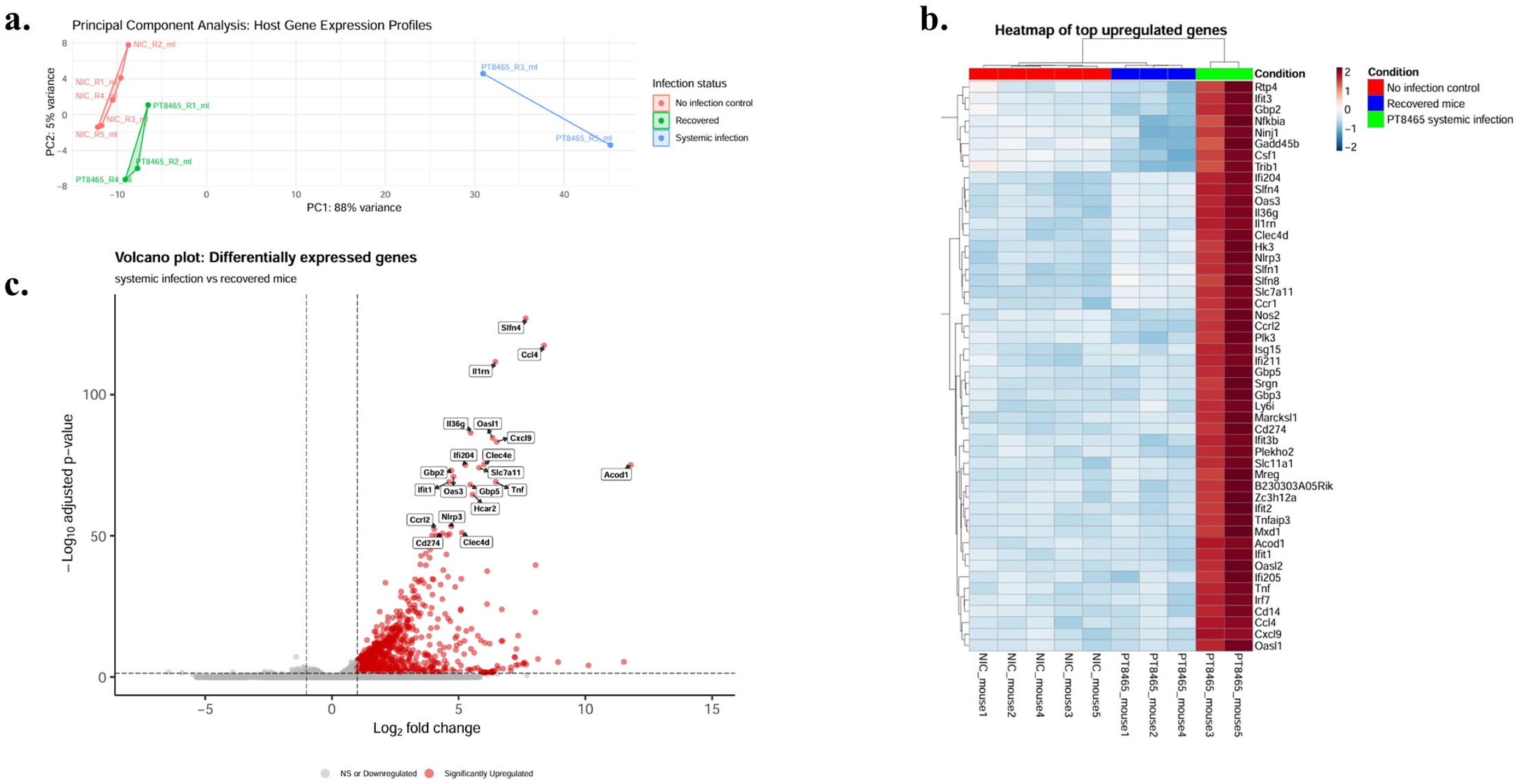
Host transcriptional responses associated with PT8465 systemic infection. (a) Principal component analysis (PCA) of mouse lung transcriptomes from PT8465-infected mice with systemic dissemination, PT8465-infected mice that recovered or cleared infection, and uninfected controls. The first two principal components explained 93% of total variance. Systemically infected mice clustered distinctly from recovered and control mice, while recovered mice clustered closer to controls, consistent with partial return toward baseline gene expression following bacterial clearance. (b) Heatmap of the top 50 most variable mouse genes across systemic infection, recovered infection, and control groups. Genes shown were predominantly upregulated in systemically infected mice, highlighting a host transcriptional signature associated with invasive PT8465 infection. Hierarchical clustering was performed using Pearson’s correlation coefficient as the distance metric. (c) Volcano plot showing differentially expressed mouse genes during PT8465 systemic infection. Genes with log₂ fold change ≥2 and adjusted *P*<0.05 were considered significant. The top 20 significantly upregulated genes are annotated, highlighting immune and inflammatory mediators associated with systemic infection.

Hierarchical clustering of the top 50 most variable mouse genes further distinguished systemically infected animals from recovered and control mice (Figure 4b). These genes were predominantly upregulated in the systemically infected group, consistent with a strong infection-associated inflammatory response. Differential expression analysis identified 165 significantly upregulated genes in systemically infected mice compared with controls or recovered animals, using a threshold of log₂ fold change ≥2 and adjusted *P*<0.05; no genes met criteria for significant downregulation (Supplementary Table 4). The most strongly induced transcripts were enriched for innate immune and inflammatory mediators. The top 20 genes, ranked by fold change and statistical significance, are highlighted in the volcano plot (Figure 4c), and their putative functions are summarized in Table 2. A complete list of significantly upregulated genes is provided in Supplementary Table 4.

**Table 2.** Functions of significantly upregulated mouse genes.

| Sr. No. | Functions | Significantly upregulated genes | References |
|---|---|---|---|
| 1 | Mobilization of neutrophils, alveolar macrophages (AMs), and dendritic cells (DCs) to the site of infection | Cxcl1, Cxcl2, Cxcl3, Cxcl9, Ccl2, Ccl3, Ccl4, Ccl7 | (64–66) |
| 2 | Acute inflammatory environment characteristic of pneumococcal sepsis | Tnf, Il1b, and Il36g | (67–70) |
| 3 | Granulopoiesis | Csf3 | (71) |
| 4 | Macrophage Activation and Bactericidal Responses | Nos2, Trem1, Fpr3 | (72–74) |
| 5 | Dendritic Cell Activation and Antigen Presentation | Ifih1, Rsad2, Ddx58, and Oasl1 | (75,76) |
| 6 | Neutrophil Expansion and IL- 17-Driven Immunity | Il17a, Csf3, Gbp5, Saa3 | (77–79) |
| 7 | Natural Killer (NK) Cells and Innate Cytotoxicity | Usp18 and Oasl2 | (80) |
| 8 | γδ T Cell Activation and IFN- Stimulated Responses | Rsad2 and Rtp4 | (81,82) |
| 9 | Balancing Inflammation and Immune Homeostasis | Il10, Mreg, Csf3r, Cd274, Nlrp3 | (83) |

### Functional enrichment and network analysis define inflammatory pathways associated with PT8465 systemic infection

To define the biological pathways associated with systemic PT8465 infection, we performed functional enrichment analyses using the Kyoto Encyclopedia of Genes and Genomes (KEGG) and Gene Ontology (GO) databases. KEGG pathway analysis showed enrichment of immune- and inflammation-related signaling pathways, consistent with the pro-inflammatory transcriptional profile identified by differential expression analysis. The most significantly enriched pathways included cytokine–cytokine receptor interaction, NOD-like receptor signaling, IL-17 signaling, Toll-like receptor signaling, JAK–STAT signaling, TNF signaling, and NF-κB signaling (Figure 5a). These pathways are central to pathogen sensing, cytokine production, inflammatory amplification, and recruitment of innate immune effector cells (84–86). GO enrichment analysis supported these findings, with significantly enriched biological processes including inflammatory response, cytokine-mediated signaling, chemotaxis, leukocyte migration, and regulation of inflammatory response. Enriched molecular functions included cytokine activity, chemokine receptor binding, receptor–ligand activity, cytokine receptor binding, and interleukin-1 binding, reflecting the prominent role of soluble inflammatory mediators in host immune activation (87–89). The top 10 enriched biological processes and molecular functions are summarized in Tables 3 and 4, respectively. Together, these analyses indicate coordinated activation of innate immune and inflammatory pathways in mice that developed systemic PT8465 infection.

**Figure 5.**
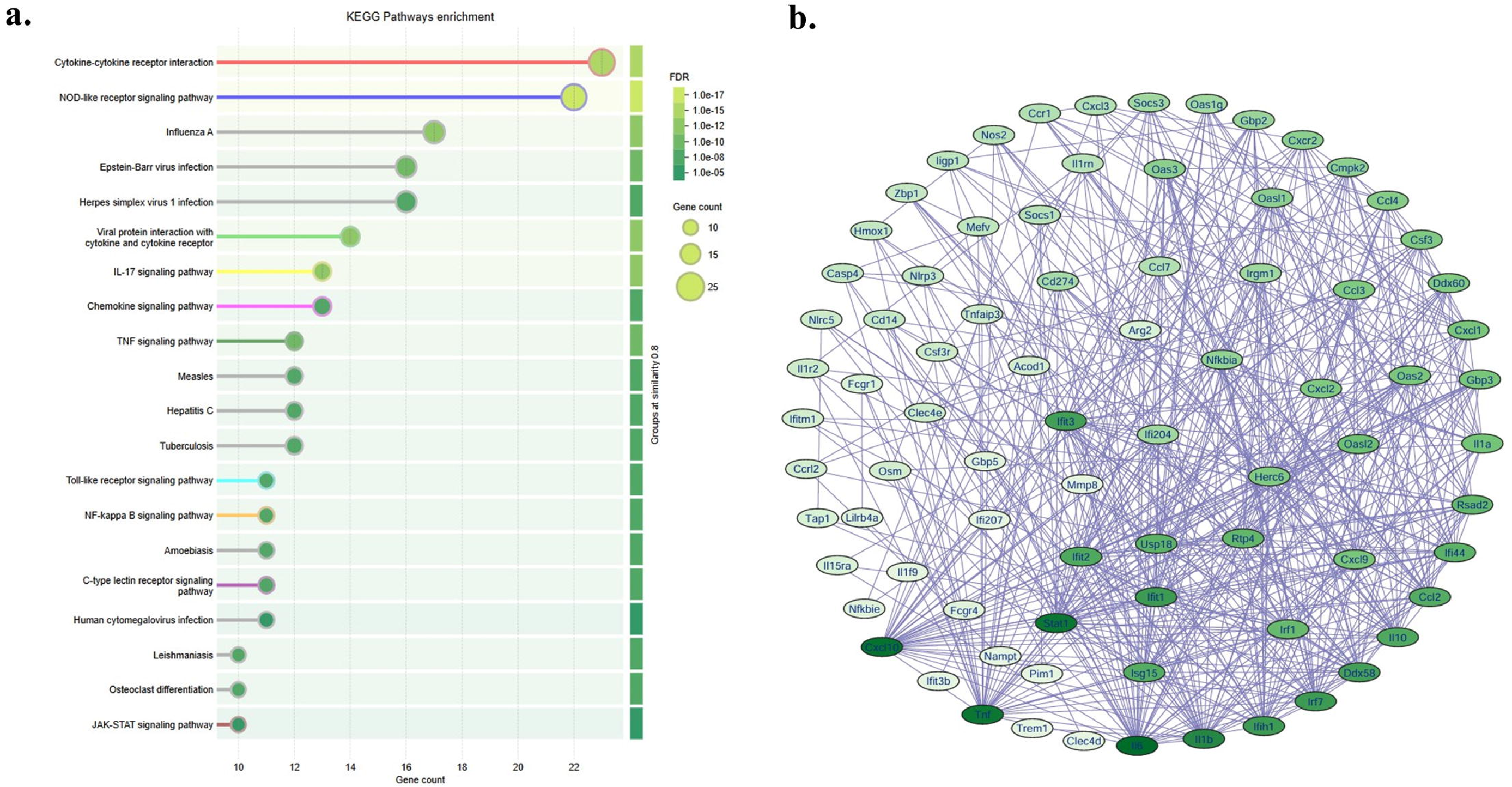
Functional enrichment and gene–gene interaction network of host responses associated with systemic infection by PT8465, a representative serotype 3 CC180/GPSC12 clade I strain. (a) KEGG pathway enrichment analysis of significantly upregulated mouse genes in mice with systemic infection caused by PT8465, a representative clade I strain. The top 20 enriched pathways are shown. Dot color represents statistical significance based on adjusted *P* values (FDR), and dot size corresponds to the number of differentially expressed genes mapped to each pathway. Enriched pathways include immune signaling, inflammatory responses, and pathogen-recognition pathways activated during invasive infection. (b) Gene–gene interaction (GGI) network of differentially expressed mouse genes associated with systemic PT8465 infection. The network was constructed using the STRING database and visualized in Cytoscape to examine molecular interactions underlying the host response. The network contains 88 nodes and 528 edges. Node color indicates connectivity degree, with darker nodes representing highly connected hub genes and lighter nodes representing genes with fewer interactions. These highly connected genes identify central inflammatory and immune-response hubs associated with systemic infection by the representative clade I strain PT8465.

**Table 3.**
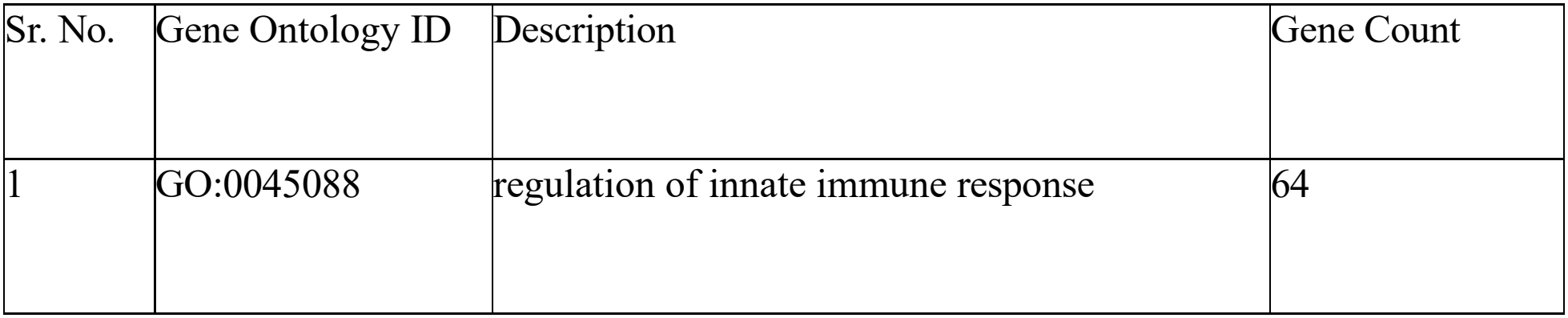
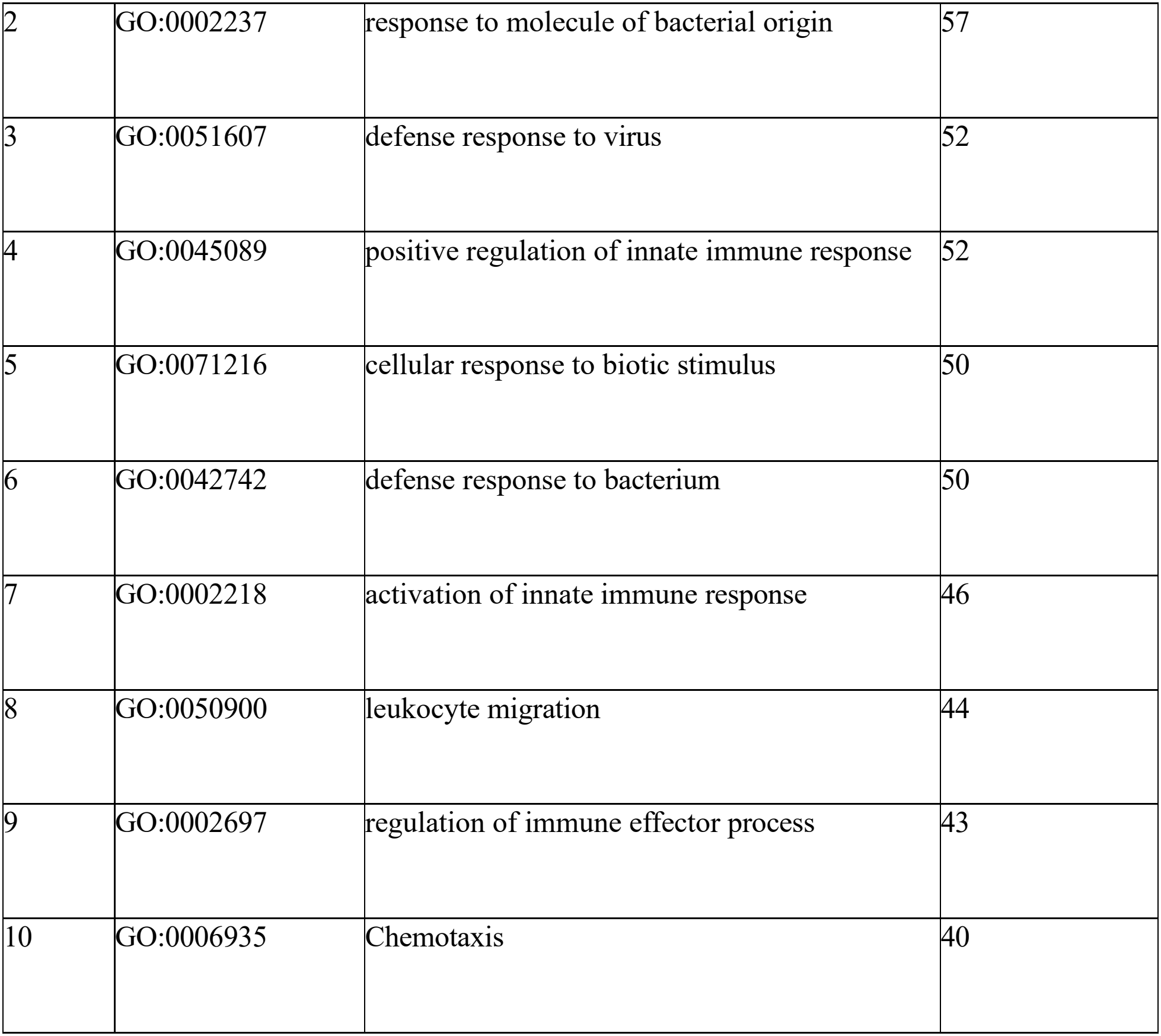
Top 10 Gene Ontology enriched biological process.

**Table 4.** Top 10 Gene Ontology enriched molecular function.

| Sr. No | Gene Ontology ID | Description | Gene Count |
|---|---|---|---|
| 1 | GO:0005126 | cytokine receptor binding | 31 |
| 2 | GO:0005125 | cytokine activity | 30 |
| 3 | GO:0004857 | enzyme inhibitor activity | 21 |
| 4 | GO:0061134 | peptidase regulator activity | 16 |
| 5 | GO:0140375 | immune receptor activity | 15 |
| 6 | GO:0061135 | endopeptidase regulator activity | 15 |
| 7 | GO:0042379 | chemokine receptor binding | 14 |
| 8 | GO:0019955 | cytokine binding | 14 |
| 9 | GO:0008009 | chemokine activity | 12 |
| 10 | GO:0038187 | pattern recognition receptor activity | 12 |

To further characterize the host transcriptional network associated with systemic infection, we constructed a gene–gene interaction (GGI) network using the STRING database and visualized the network in Cytoscape. The resulting network contained 88 nodes and 528 edges, indicating dense interconnectivity among infection-associated immune genes (Figure 5b). Ten genes emerged as highly connected hubs, each with more than 25 interactions. These included *Il6*, *Tnf*, *Il1b*, *Ifih1*, *Ddx58*, *Ifit1*, *Ifit3*, *Stat1*, and *Irf7*, which are involved in cytokine signaling, microbial sensing, interferon-associated responses, and inflammatory regulation (90–94). The top hub genes are summarized in Table 5. This network-based analysis highlights central inflammatory and antimicrobial response genes associated with invasive PT8465 infection and identifies candidate host markers for the transition from localized infection to systemic disease.

**Table 5.**
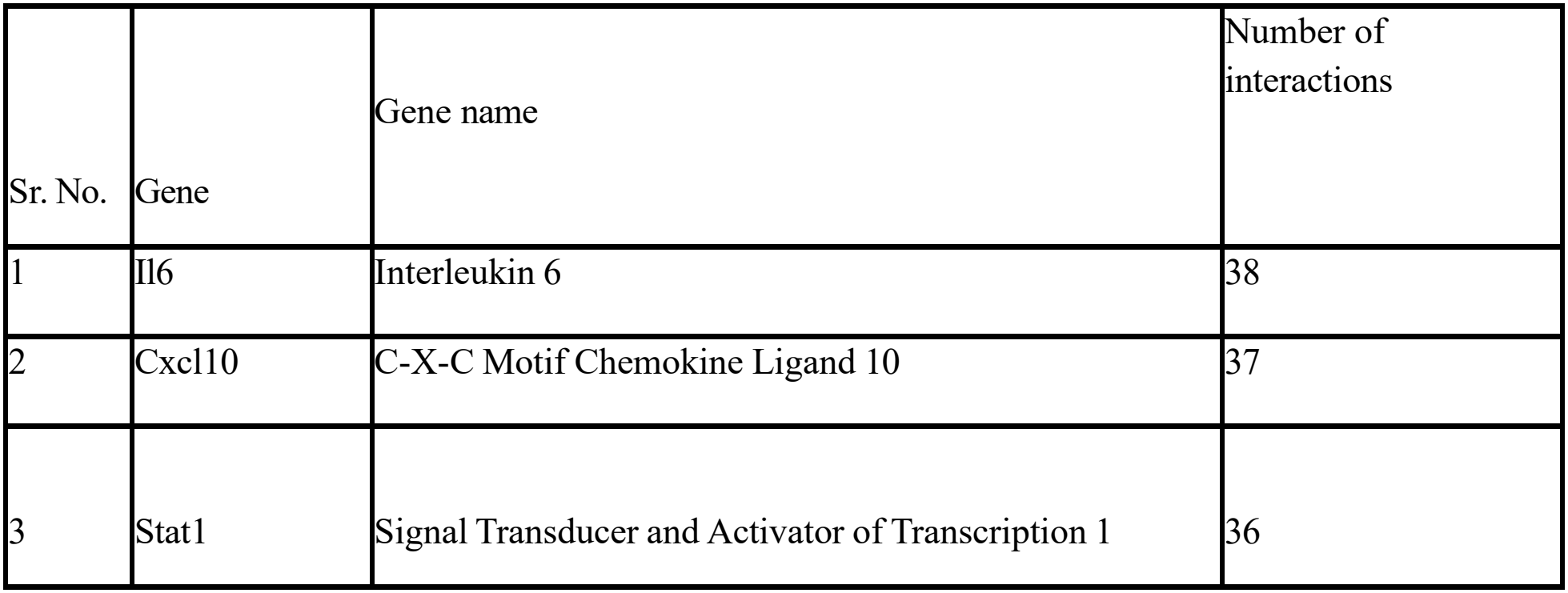
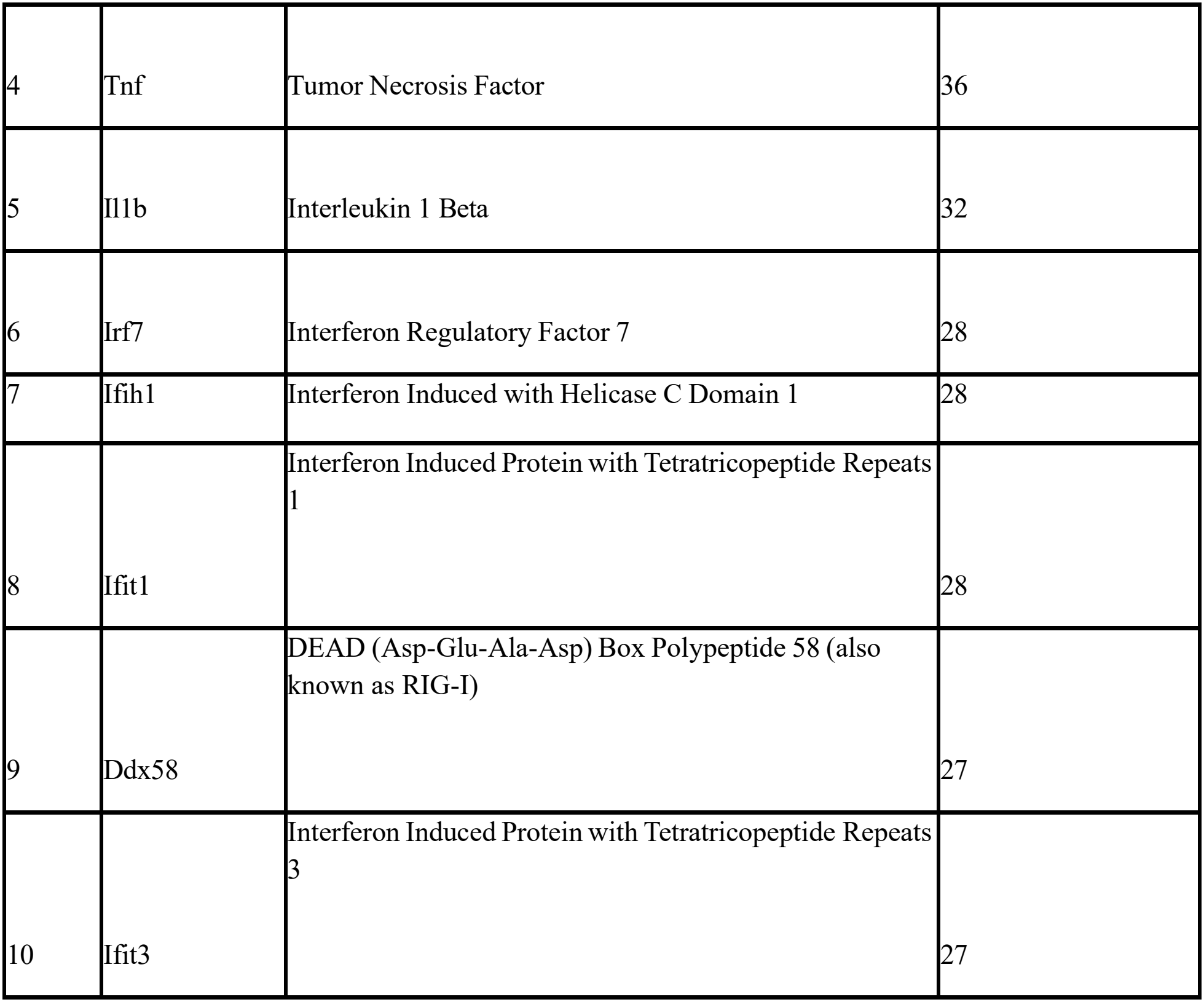
Gene-gene interaction network top 10 hub genes.

## Discussion

Despite widespread use of pneumococcal conjugate vaccines, *S. pneumoniae* serotype 3 remains a major contributor to IPD. Its persistence is characterized by substantial regional variation in lineage dynamics within the dominant CC180/GPSC12 background, indicating that post-vaccine serotype 3 success is unlikely to be explained by a single mechanism. In several settings, including the US and UK, the lineage designated clade II has increased following PCV13 introduction (14) (21), whereas other regions, including Portugal and Spain, continue to report predominance of clade I-associated populations (95). These contrasting patterns suggest that serotype 3 persistence reflects the combined effects of local selective pressures, genome content variation, antimicrobial exposure, transmission dynamics, and lineage-specific host interactions. Within this broader epidemiological framework, our integrated pangenomic, transcriptomic, and murine infection analyses support a model in which closely related serotype 3 CC180 strains can occupy distinct pathogenic and ecological states. PT8465, a representative clade I strain, produced stochastic but severe systemic infection in a subset of mice, accompanied by high bacterial burdens, recovery of bacterial transcripts, and robust pulmonary inflammatory activation. In contrast, ND6401, a representative clade II strain, showed limited bacterial recovery and minimal inflammatory activation under the same conditions, but carried accessory genome features associated with antimicrobial resistance, mobile genetic elements, and toxin–antitoxin systems. Pangenome reconstruction and in vitro transcriptomic profiling showed that ND6401 carries an accessory genome profile consistent with antimicrobial resistance and MGE–mediated adaptation. In this representative clade II strain, the antimicrobial resistance genes *ermB*, *tetM*, and *cat* were present, transcriptionally detected, and co-localized with Tn916-like and conjugation-associated genes within a genomic region consistent with a composite ICE-like element. These genotypic findings were concordant with the phenotypic susceptibility profile of ND6401, which showed high-level resistance to erythromycin and clindamycin and a higher ceftriaxone MIC than the other closed-genome strains analyzed. Related clade II strains in the closed-genome set also carried overlapping resistance determinants, although Tn916-associated content was not universal across all clade II isolates, emphasizing accessory genome heterogeneity within this lineage (21). These findings are consistent with prior population genomic studies showing enrichment of antimicrobial resistance determinants and MGE among expanding clade II-associated serotype 3 CC180 isolates (19,21,96–98). Rather than implying that these elements directly increase acute virulence, our data support a model in which ICE-like loci and resistance-associated accessory genes may enhance clade II fitness in antibiotic-exposed environments, prolong persistence, and increase opportunities for transmission or further genetic diversification. Because clade II isolates also differ in competence-associated loci, future work will be needed to distinguish the relative contributions of natural transformation, ICE-mediated transfer, and prolonged carriage duration to clade II diversification (99).

Toxin–antitoxin systems provide another potential mechanism by which accessory genome variation may influence serotype 3 ecology. ND6401 uniquely expressed the AbiE toxin–antitoxin system, composed of the AbiEii toxin and AbiEi antitoxin (Supplementary Figure 2a). AbiE-family systems have been associated with abortive infection, phage defense, and growth modulation, suggesting that this locus may contribute to stress tolerance or protection against phage predation in the representative clade II strain (100). This finding is particularly relevant in light of prior work showing that prophage content can influence GPSC12 evolution. For example, φOXC141 has been shown to modify regulatory RNA and alter competence in some clade I populations, although φOXC141 was absent from PT8465 and was not detected among the US sampled genomes analyzed here (18,19,21). Thus, rather than implicating φOXC141 directly in the phenotypes observed in this study, these findings support the broader concept that mobile genetic elements and accessory loci can shape pneumococcal fitness, defense, and evolvability. ND6401 also expressed a complete PezAT module, whereas PT8465 expressed *pezT* without detectable *pezA* expression under the conditions tested (Supplementary Figure 2b). Because PezAT can influence cell-wall synthesis, growth regulation, β-lactam susceptibility, and competence-associated phenotypes, differences in PezAT locus structure or regulation may contribute to strain-specific stress responses (101). However, the apparent absence or lack of detectable *pezA* expression in PT8465 requires confirmation across additional clade I genomes and experimental validation of locus integrity. Together, the AbiE and PezAT findings identify candidate persistence- and defense-associated loci that may contribute to the ecological success of ND6401-like clade II strains, but their functional roles will require targeted mutagenesis, phage challenge, and stress-survival assays.

The in vivo infection experiments revealed a striking threshold-like phenotype during PT8465 infection. Rather than producing uniformly lethal disease, PT8465, the representative clade I strain, generated heterogeneous outcomes at the selected intermediate inoculum: a subset of mice cleared or controlled infection by 3 dpi, whereas others developed high pulmonary burdens, bacteremia, splenic dissemination, detectable bacterial transcripts, and robust pulmonary immune activation. We interpret this not simply as experimental variability, but as evidence that this model captures a transition state between mucosal containment and systemic invasion. Many pneumococcal infection studies use high inocula that reliably produce severe disease, but such models may bypass the host and bacterial processes that determine whether infection is contained or progresses to invasive disease. In contrast, the intermediate-dose model used here appears to capture a near-threshold state in which a subset of PT8465-infected animals progressed from mucosal containment to systemic dissemination, marked by high pulmonary burden, bacteremia, splenic spread, and amplified inflammatory activation (102–104). ND6401, the representative clade II strain, did not cross this threshold under the same conditions at 3 dpi, showing limited bacterial recovery and minimal inflammatory activation. Importantly, this finding should not be interpreted as evidence that clade II strains are clinically unimportant or incapable of causing invasive disease in humans, as clade II-associated isolates contribute substantially to IPD in multiple populations (14,21). This observation is consistent with a model in which clade II epidemiological success may reflect enhanced carriage, persistence, or transmission opportunity rather than increased acute invasiveness. This interpretation is compliments prior work showing that clade II strains can exhibit reduced virulence or invasiveness in murine disease models while maintaining features associated with prolonged colonization or epidemiological expansion (19,96,110,111).

The host transcriptional response in mice that developed PT8465 systemic infection was characterized by a coordinated innate inflammatory program. Differential expression, pathway enrichment, and network analyses showed strong induction of cytokine and inflammatory signaling pathways, including cytokine–cytokine receptor interaction, IL-17 signaling, NOD-like receptor signaling, Toll-like receptor signaling, JAK–STAT signaling, TNF signaling, and NF-κB signaling (84–89,107–110). This profile included upregulation of canonical inflammatory mediators, including *Tnf*, *Il1b*, and *Il6*, which are central to severe pneumococcal disease and sepsis-associated inflammation (112–117). Chemokines including *Cxcl1*, *Cxcl2*, and *Cxcl3* were also strongly induced, consistent with neutrophil mobilization and the increased pulmonary neutrophil recruitment observed by flow cytometry (32,65,127,128). In parallel, upregulation of *Ifih1*, *Ddx58*, *Ifit1*, *Ifit3*, *Stat1*, *Irf7*, *Rsad2*, and *Rtp4* revealed a prominent interferon-stimulated transcriptional signature, including genes commonly associated with type I IFN responses. This finding is particularly interesting given evidence that type I IFN signaling can either promote pneumococcal dissemination or protect against invasive disease, depending on the infecting strain and experimental context (111,112). Whether the interferon-associated response observed during PT8465 infection contributes to invasive progression or reflects the increased bacterial burden and inflammation associated with established systemic disease remains unresolved. Concurrent upregulation of *Il10* and *Cd274* suggests engagement of potential counter-regulatory mechanisms, whereas *Nlrp3* is consistent with inflammasome-associated inflammatory signaling (90–94,130,131). Additional induction of genes associated with granulopoiesis and macrophage activation, including *Csf3*, *Nos2*, *Trem1*, and *Fpr3*, further supports a broad innate immune activation during systemic PT8465 infection. Together, these findings identify a coordinated inflammatory and interferon-associated host response that may be relevant to the transition from localized infection to systemic disease.

Bacterial transcript recovery from systemically infected mice provided an in vivo snapshot of PT8465 gene expression during invasive disease. Among the highly expressed bacterial genes were surface-associated and host-interaction factors, including *bgaA*, *pavB*, *phtD*, and *eno*, which have been implicated in adhesion, extracellular matrix binding, complement modulation, and immune evasion (113–115). PT8465 also expressed genes involved in metal acquisition and nutritional immunity, including *psaA*, *adcA*, and members of the *zmp* family, consistent with the importance of manganese, zinc, and other divalent cation acquisition during pneumococcal survival in host tissues (51,116–118). In addition, *spxB* and *pepO* were highly expressed during systemic infection, linking central metabolism, oxidative stress, proteolysis, and host interaction to the invasive PT8465 transcriptional state (114,119,120). These findings do not establish that individual genes are required for dissemination, but they identify candidate bacterial programs active during the transition to systemic disease. Future functional studies using targeted mutants, competitive infection assays, and matched-burden models will be needed to determine whether these factors contribute causally to mucosal barrier breach, bloodstream survival, or inflammatory activation.

These bacterial expression and pangenome findings have implications for understanding heterogeneity in serotype 3 pathogenesis among strains that share the same serotype and clonal complex. Serotype 3 is often treated as a capsule-defined problem, but our data reinforce that closely related CC180/GPSC12 strains can differ substantially in accessory genome content, antimicrobial resistance determinants, surface-associated proteins, and in vivo disease phenotype. Variation in immunologically relevant proteins such as PspA, PspC, and members of the Pht family may alter host recognition, complement deposition, antibody binding, or immune accessibility, providing a possible route for serotype-independent differences in immune interaction (121–124). At the same time, the high expression of proteins such as PhtD, PsaA, AdcA, BgaA, PavB, Eno, SpxB, and PepO during PT8465 systemic infection suggests that invasive disease is associated with coordinated expression of adhesins, metal-acquisition systems, metabolic enzymes, and immune-modulatory factors (26,27,29,30,51,113–120,125,126). While these data do not directly establish vaccine efficacy or therapeutic utility, they highlight the need to consider lineage-level antigenic and functional variation when interpreting serotype 3 epidemiology and when prioritizing conserved targets for future intervention studies.

This study has several limitations that should guide interpretation and future work. First, the in vivo and dual RNA-seq experiments focused on representative strains rather than multiple isolates per clade. Therefore, the differences observed between PT8465 and ND6401 should be interpreted as strain-level phenotypes that are consistent with broader clade-associated trends, but not as definitive proof of fixed clade-wide traits. Second, the analysis was performed at a single time point, 3 dpi, which limits resolution of early colonization events, the timing of bacterial clearance, and later stages of dissemination or recovery. Third, bacterial transcriptomic analysis was possible only in the subset of PT8465-infected animals that developed systemic infection, limiting statistical power and preventing direct comparison of bacterial gene expression across all infection outcomes. Fourth, because we did not perform a nasopharyngeal carriage or transmission experiment, conclusions about clade II persistence and colonization fitness are inferred from prior studies rather than directly demonstrated here (21,96,105,106). Finally, although the murine intranasal model provides a useful system for studying bacterial burden, immune activation, and dissemination, species-specific differences in pneumococcal tropism and host immunity limit direct extrapolation to human disease. Future studies should incorporate larger strain panels, longitudinal sampling, matched-burden comparisons, targeted mutant analysis, and dedicated colonization models to test whether the candidate bacterial and host pathways identified here causally influence the transition from mucosal containment to invasive disease.

In conclusion, this study provides a multi-omic analysis of divergent serotype 3 CC180/GPSC12 strains and identifies distinct strain-associated phenotypes relevant to post-vaccine serotype 3 epidemiology. PT8465, a representative clade I strain, produced a near-threshold infection phenotype in which a subset of animals progressed from apparent containment to systemic dissemination, bacterial transcriptional activity, and robust pulmonary inflammation. In contrast, ND6401, a representative clade II strain, showed limited acute invasiveness at 3 dpi under the same experimental conditions, but carried accessory genome features associated with antimicrobial resistance, mobile genetic elements, and toxin–antitoxin systems. Together, these findings support a model in which acute invasive potential and ecological fitness are separable traits within serotype 3 CC180/GPSC12. More broadly, our work highlights the importance of integrating population genomics with functional infection models to understand variation in pathogenesis among closely related pneumococcal strains sharing the same serotype and clonal complex.

## Materials and Methods

### *S. pneumoniae* strains and inoculum preparation

Nine *Streptococcus pneumoniae* serotype 3 strains were included in this study, representing two lineages within CC180/GPSC12: clade I and clade II, using the Azarian et al clade nomenclature (34). These strains were originally isolated during a longitudinal pneumococcal carriage study conducted among children in Massachusetts between 2000 and 2014 and were selected because they capture phylogenetic diversity observed within a broader global sample of serotype 3 CC180/GPSC12 genomes (127). Complete genome sequences for all nine strains were previously generated using a hybrid assembly approach combining Oxford Nanopore Technologies long-read sequencing and Illumina short-read data, resulting in fully closed genome assemblies (34). Strain metadata, including clade assignment, accession number, source, antimicrobial susceptibility profiles, genotypic antimicrobial resistance determinants, and φOXC141 prophage status, are provided in Supplementary Table 1.

For in vivo experiments, PT8465 was selected as a representative clade I strain and ND6401 was selected as a representative clade II strain. D39, a serotype 2 laboratory reference strain, was included as a non-serotype 3 pneumococcal comparator. Strains were streaked from frozen stocks stored at −80 °C onto tryptic soy agar plates supplemented with 5% sheep blood and incubated overnight at 37 °C in 5% CO₂. Individual colonies were inoculated into Todd–Hewitt broth supplemented with 0.5% yeast extract (THY) and grown at 37 °C in 5% CO₂ to mid-logarithmic phase, defined as an optical density at 620 nm (OD₆₂₀) of 0.5–0.7. Cultures were then prepared in sterile PBS for intranasal inoculation. For the standardized infection experiments, bacterial suspensions were adjusted to 10⁵ CFU/mL, and mice received 50 µL intranasally, corresponding to approximately 5 × 10³ CFU per mouse. Final inocula were confirmed by serial dilution and plating on blood agar.

### *S. pneumoniae* serotype 3 pangenome construction

To catalogue coding sequence diversity among the serotype 3 strains used in this study, we performed pangenome analysis on nine fully closed *S. pneumoniae* serotype 3 CC180/GPSC12 genomes (19). The clade I group included PT8465, LE4448, CH2439, and CH2241, whereas the clade II group included NP7536, ND6401, MD5403, NP7513, and BR1268. Whole-genome sequencing data for these strains are available in the NCBI Sequence Read Archive under BioProject accession PRJNA437292, and closed genome assemblies were generated previously using hybrid long- and short-read assembly (34).

Pangenome analysis was performed using a custom pipeline available at https://github.com/J22160/Pangenomics_Pipeline. Gene prediction and functional annotation were performed using the National Center for Biotechnology Information Prokaryotic Genome Annotation Pipeline (NCBI PGAP). Orthologous gene clusters were defined using a 95% sequence identity threshold. Core genes were defined as gene clusters present in all nine genomes, whereas accessory genes were defined as gene clusters present in a subset of genomes. Functional annotation of gene clusters was performed using eggNOG-mapper v2.1.9 (128) with the eggNOG v5.0 database (129), enabling orthology-based functional assignment and classification into clusters of orthologous groups (COGs).

#### Lethal dose assessment for mouse infection model

To identify an inoculum suitable for downstream infection experiments, we performed a 14-day dose-ranging survival study with PT8465, ND6401, and D39. Bacterial cultures were diluted in sterile PBS to final concentrations of 10⁷, 10⁶, 10⁵, 10⁴, 10³, and 10² CFU/mL. Each C57BL/6J mouse was intranasally inoculated with 50 µL of bacterial suspension, corresponding to delivered doses of approximately 5 × 10⁵, 5 × 10⁴, 5 × 10³, 5 × 10², 50, and 5 CFU per mouse, respectively. A total of 108 mice were used, with six mice per strain-dose group. Mice were monitored daily for clinical signs of disease, morbidity, and mortality for 14 days. Based on survival and morbidity patterns, an intermediate inoculum of approximately 5 × 10³ CFU per mouse was selected for subsequent bacterial burden, flow cytometry, and dual RNA-seq experiments, and 3 dpi was selected as the endpoint for tissue collection.

### *In vivo* infection model

C57BL/6J mice obtained from the Jackson Laboratory and housed at UCF’s Lake Nona vivarium were used for all studies. All experimental animal procedures were approved and conducted in accordance with the University of Central Florida’s Animal Care and Use Committee’s guidelines under protocol number 202300114. Female and male mice, 8-12 weeks old, were used in dose ranging experiments, with no differences in susceptibility between sexes observed. 32 Male mice were used in experiments comparing outcomes of 5×10^3^ CFU infection across strains. All mice were intranasally inoculated with 50 µL of bacterial suspension in sterile PBS, under isoflurane anesthesia. Control mice received 50 µL of sterile PBS without bacteria. Mice were euthanized by cervical dislocation at 3 dpi, and lungs, spleens, and blood were aseptically harvested for downstream analyses, including bacterial burden quantification, RNA extraction, and flow cytometry, as illustrated in Supplementary Figure 5. For bacterial burden quantification and RNA-seq analysis, five mice per infection group were assigned to PT8465, ND6401, D39, or PBS control groups. For immune cell profiling, three mice per group were assigned to PT8465, ND6401, D39, or PBS control groups. Lung tissue from the bacterial burden/RNA-seq cohort was used for host transcriptomic analysis, and bacterial transcriptomic analysis was performed only for samples with sufficient pneumococcal read recovery.

### Bacterial burden analysis

Lung and spleen tissues and whole blood samples were processed for bacterial burden quantification. Tissues were homogenized in 500 µL of sterile PBS using tissue-grinding pestles. Serial 10-fold dilutions were prepared in sterile PBS in 96-well plates by transferring 10 µL of sample into 90 µL of PBS. From each dilution, 10 µL aliquots were plated in quadruplicate on blood agar plates and incubated overnight at 37°C in 5% CO₂. CFU were calculated by averaging colony counts from quadruplicate spots and applying the appropriate dilution factor. Bacterial loads were expressed as CFU per organ for lung and spleen homogenates and CFU per milliliter for blood.

### Multicolor fluorescence-activated cell sorting analysis

Multicolor flow cytometry was performed to characterize pulmonary immune cell populations in infected and control mice. Briefly, lung tissues were processed into single-cell suspensions that were washed, counted, and resuspended at 1×10^7^ cells/mL in FACS buffer (PBS plus 0.5% BSA and 0.02% sodium azide). 1×10^6^ cells were resuspended in 100 μL per sample and incubated on ice with 1 μg of CD16/CD32 blocking Ab (2.4G2;BioXCell) and optimized concentrations of the following fluorochrome-labeled Abs (sourced from BioLegend, BD Biosciences, or ThermoFisher). anti-CD45.2 (104, PE-Cy7), anti–Ly-6C (HK1.4, FITC), anti–MHC-II (M5/114.15.2, PerCP), anti-CD11c (N418, efluor-450), anti-SiglecF (E50-2440, APC-Cy7), anti-CD64 (S18017D, APC), anti-NK1.1 (PK136, PE), anti-B220 (RA3-6B2, V500), anti-CD90.2 (53-2.1, efluor-450), anti-CD4 (RM4.5, PE), anti–GR-1 (RB6-8C5, PE), anti-γδTCR (eBioGL3, APC), anti-CD3 (17A2, PerCP), and anti-CD11b (M1/70, APC).. Zombie NIR Fixable Viability dye was used to discriminate live leukocytes. Samples were acquired using a CytoFlex instrument (Beckman Coulter) with data were analyzed using FlowJo (BD Biosciences) and gating strategies published in our previous studies (Finn et al., JCI Insight, 2024; Dhume et al., Mucosal Immunology, 2025) to identify within CD45.2^+^ cells: Neutrophils (Gr-1^+^C11b^+^MHC-II^-^), γδ T cells (CD90.2^+^, CD3^+^, γδ TCR^+^, MHC-II^-^), NK cells (NK1.1^+^CD3^-^MHC-II^-^), Eosinophils (CD11b^+^Siglec F^+^, MHC-II^-^), Macrophages (MHC-II^+^CD11c^+^CD64^+^B220^-^), and Dendritic Cells (MHC-II^+^, CD11c^+^,CD64^-^, B220^-^).

### RNA extraction and sequencing

Total RNA was extracted from bacterial cultures and lung homogenates using the Qiagen RNeasy Mini Kit (Cat# 74104; Qiagen, Valencia, CA, USA) following the manufacturer’s instructions. RNA quality and concentration were assessed using a Qubit 4 Fluorometer (Thermo Fisher Scientific, Waltham, MA, USA). Two distinct sample sets were prepared: (1) bacterial cultures grown in THY medium (three biological replicates per strain, totaling nine samples) and (2) lung homogenates from infected and control mice (five biological replicates per serotype 3 strain (both clade I and clade II), four replicates for D39, and five replicates for non-infection control, totaling 19 samples). For library preparation, total RNA was processed using the Illumina Stranded Total RNA Prep Ligation with Ribo-Zero Plus Microbiome kit along with Illumina Unique Dual Indexes, enabling efficient depletion of ribosomal RNA and compatibility with dual RNA sequencing. Sequencing was performed at SeqCoast (https://seqcoast.com/) on the Illumina NextSeq 2000 platform using a 300-cycle flow cell kit to generate 2 × 150 bp paired-end reads. Sequencing depth averaged 25 million reads per lung homogenate sample and 12 million reads per bacterial culture sample.

### Dual-RNASeq analysis

Dual-RNASeq raw sequencing data were analyzed using a custom bioinformatics pipeline available at https://github.com/J22160/DualRNASeq_Pipeline. Host-derived reads were aligned to the *Mus musculus* reference genome (GRCm39) using STAR v2.7.11b (39), with gene annotation obtained from GENCODE (release M35). Gene expression was subsequently quantified using Salmon v1.10.0 (130), and gene-level count matrices were generated for downstream differential expression analysis. Unmapped reads from the host alignment were taxonomically classified using Kraken2 (40) with the standard database (k2_standard_08gb_20240605.tar.gz), retrieved on June 5, 2024. Reads classified as bacterial were subsequently used for downstream pathogen transcriptomic analyses.

Differential gene expression analysis was performed using *DESeq2* (131) in RStudio v4.4.3, with significance thresholds set at |log₂(fold change)| > 2 and adjusted p-value < 0.05. GO and KEGG pathway enrichment analyses were performed using the RNAlytics available at https://github.com/J22160/RNAlytics. Gene-gene interaction networks were constructed in Cytoscape (v3.9.1) using STRING database (132) to identify hub genes and regulatory nodes based on degree centrality and network connectivity.

### Pan-transcriptomic analysis

RNA-seq data generated from in vitro bacterial cultures of *S. pneumoniae* serotype 3 strains PT8465 and ND6401 were processed using a custom bioinformatics pipeline. High-quality sequencing reads were pseudo-aligned to the serotype 3 reference pangenome constructed from the nine closed genomes using Salmon v1.10.0 in selective-alignment mode (77), enabling reference-aware quantification of transcript abundance. Transcript expression levels were normalized as transcripts per million (TPM), and gene-level abundance estimates were extracted for downstream analysis.

To assess transcriptional activity of accessory genes, RNA-seq expression data from PT8465 and ND6401 were integrated with the gene presence–absence matrix generated from the pangenome analysis. Accessory genes were prioritized for functional annotation and visualization if they were present and transcriptionally active in one representative strain, defined as TPM >100, and absent or not detected in the comparator strain. Functional annotations were assigned using eggNOG-mapper as described above. To visualize the relationship between gene presence–absence and expression across biological replicates, circular ideogram plots were generated using the *circlize* R package v0.4.16 (133).

## Acknowledgements

We thank the UCF Lake Nona Vivarium team for their excellent care of the animals and the Lake Nona Flow Cytometry Core for their services and support. All animal protocols were approved by the University of Central Florida’s Institutional Animal Care and Use Committee (IACUC; PROTO202300114).

