## Supplementary figures and images for "Multi-omic profiling of divergent serotype 3 *Streptococcus pneumoniae* CC180 strains in a murine infection model reveals distinct invasive-associated phenotypes"

### Supplemental Figure 1

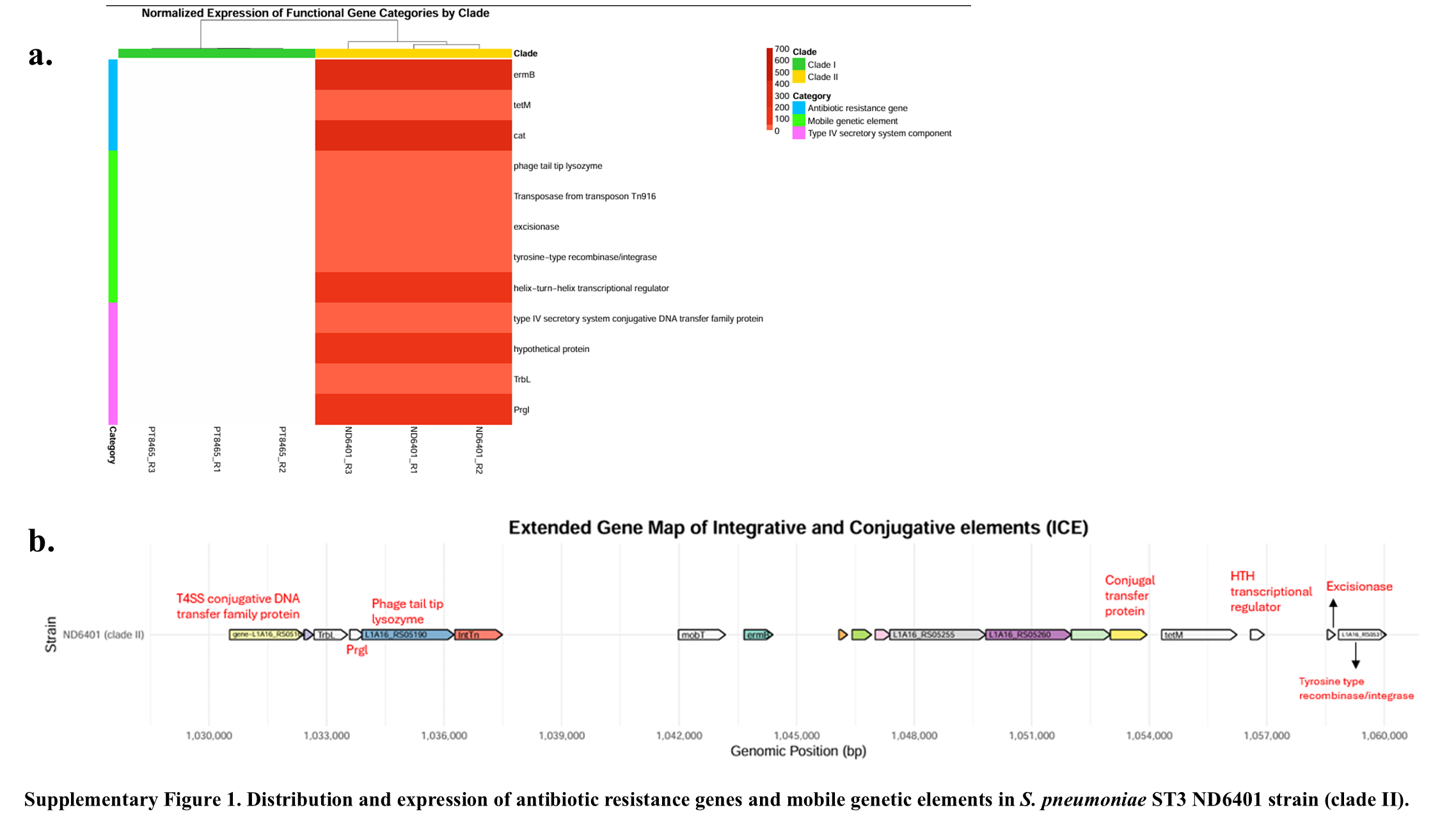

### Supplemental Figure 2

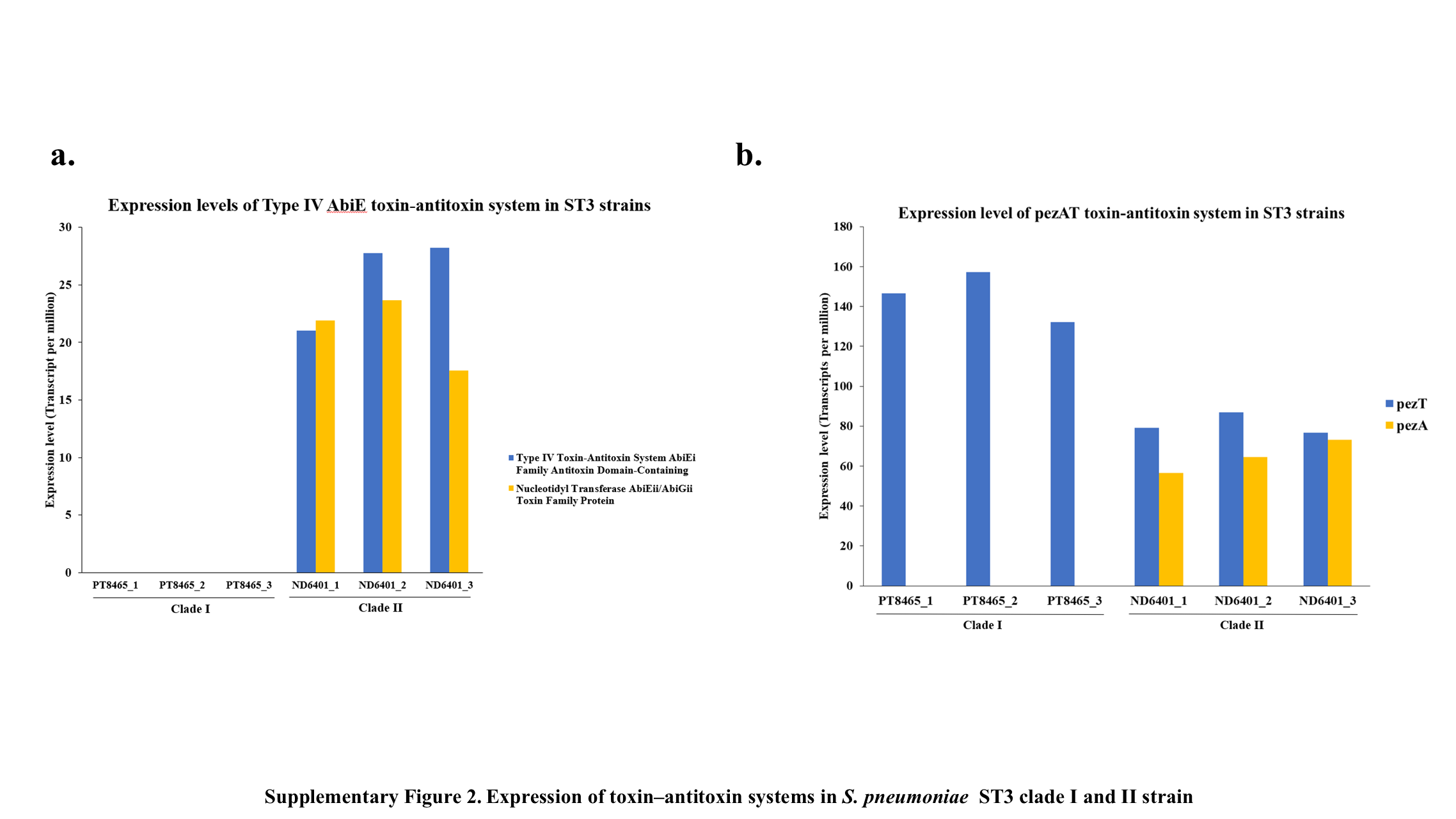

### Supplemental Figure 3

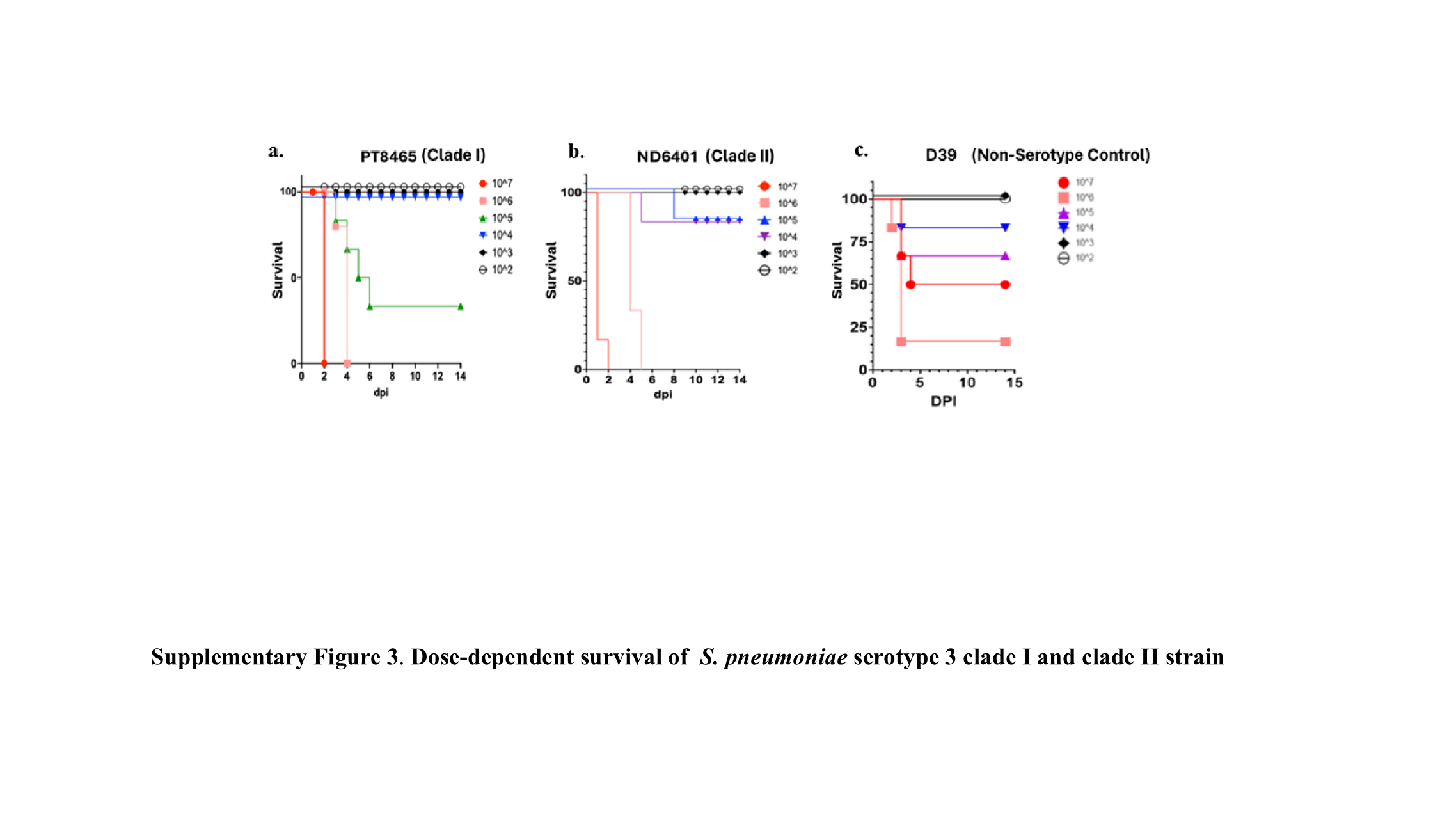

### Supplemental Figure 4

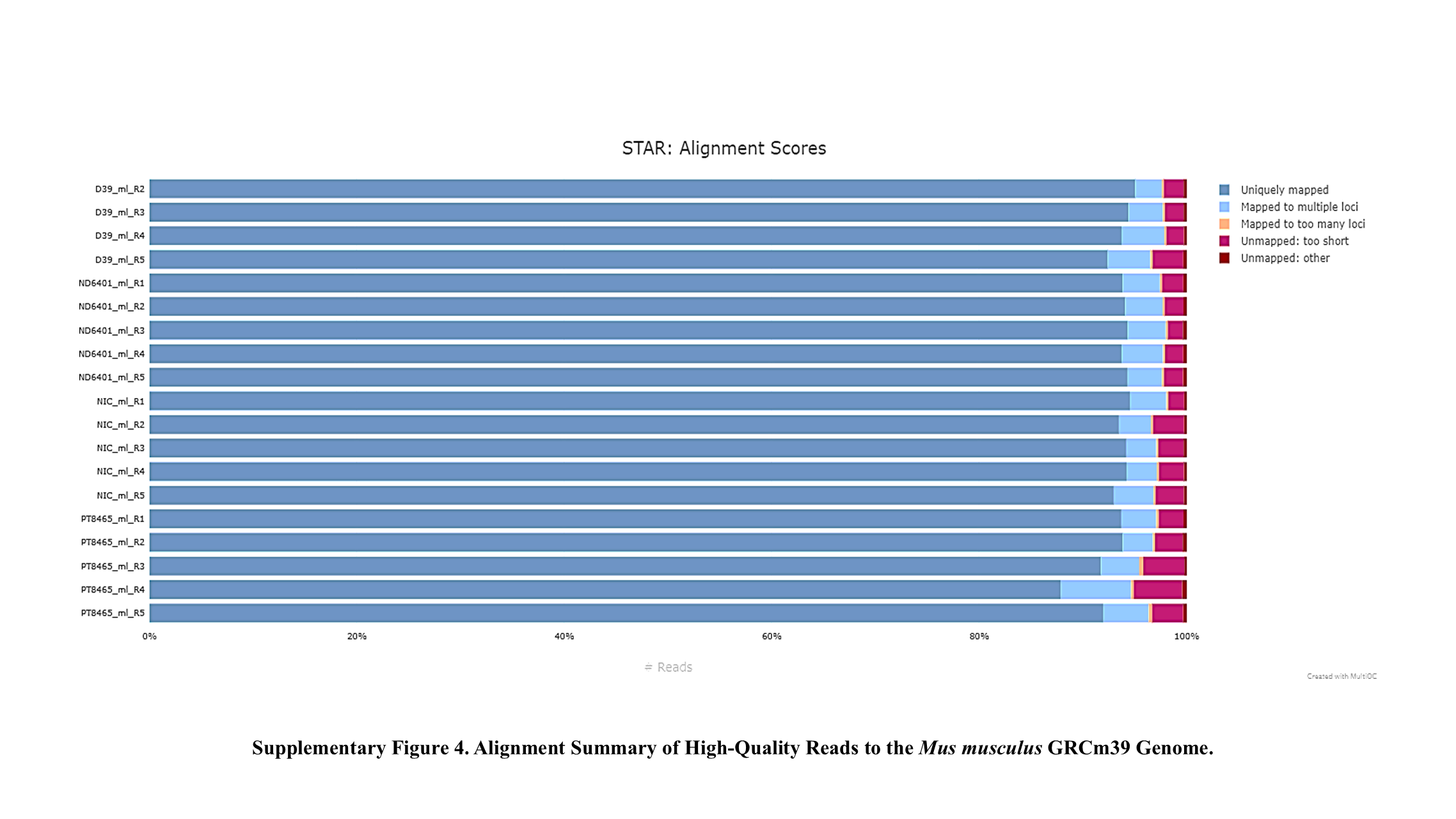

### Supplemental Figure 5

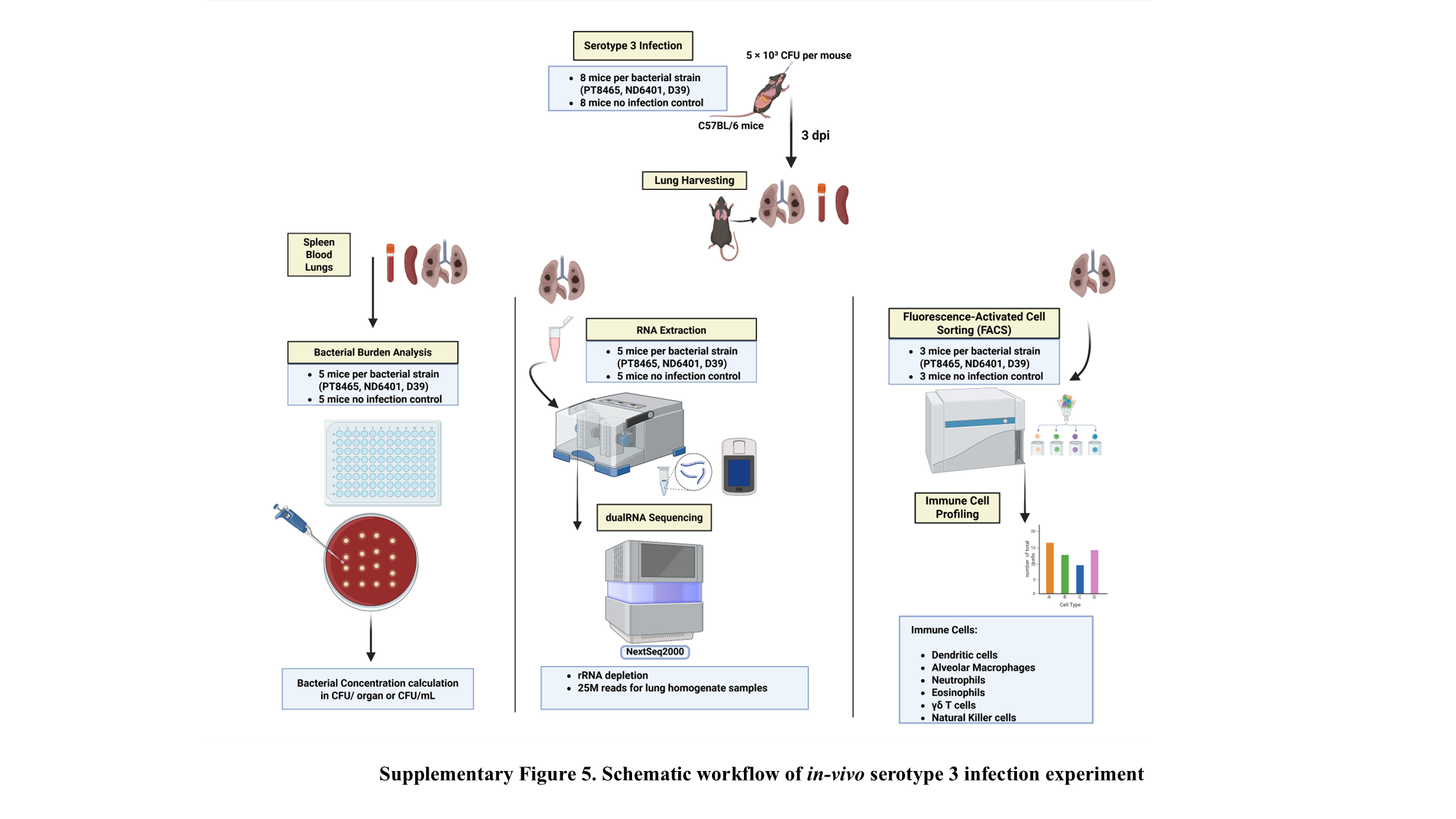
